# Highly Sensitive, Accelerated and Bias-Aware HLA class I and II Immunopeptidomics Methodology Benchmarked Utilizing dda- and dia-PASEF

**DOI:** 10.64898/2026.12.16.774506

**Authors:** Nefise Çelebi, Kristina Marx, Sonia Colicchia, Jonathan R. Krieger, Dennis Trede, Albert J.R. Heck, Fabio Marino

## Abstract

The immunopeptidome, the repertoire of peptides displayed by human leukocyte antigen (HLA) class I and II complexes, defines which antigens are visible to T cells, and can therefore be targeted therapeutically. Current mass spectrometry-based methods identify tens of thousands of these peptides, yet workflows are slow, lack sensitivity, and are prone to purification biases, hampering antigen discovery from limited samples. Here, we present a magnetic bead-based workflow to sequentially purify HLA class I and II peptides in approximately 6 hours. We found that different purification strategies biased recovery toward specific HLA alleles, skewing the identified repertoire. Fine-tuned dda- and dia-PASEF acquisitions on the timsTOF Ultra delivered high performance from minimal input and biopsy-sized tissues (10 mg), with DIA retaining identification depth and reproducibility down to 62,000 cells. The newly released timsUltra AIP increased peptide identifications up to fourfold over the timsTOF Ultra, especially at the lowest inputs.

**Graphical Abstract:** 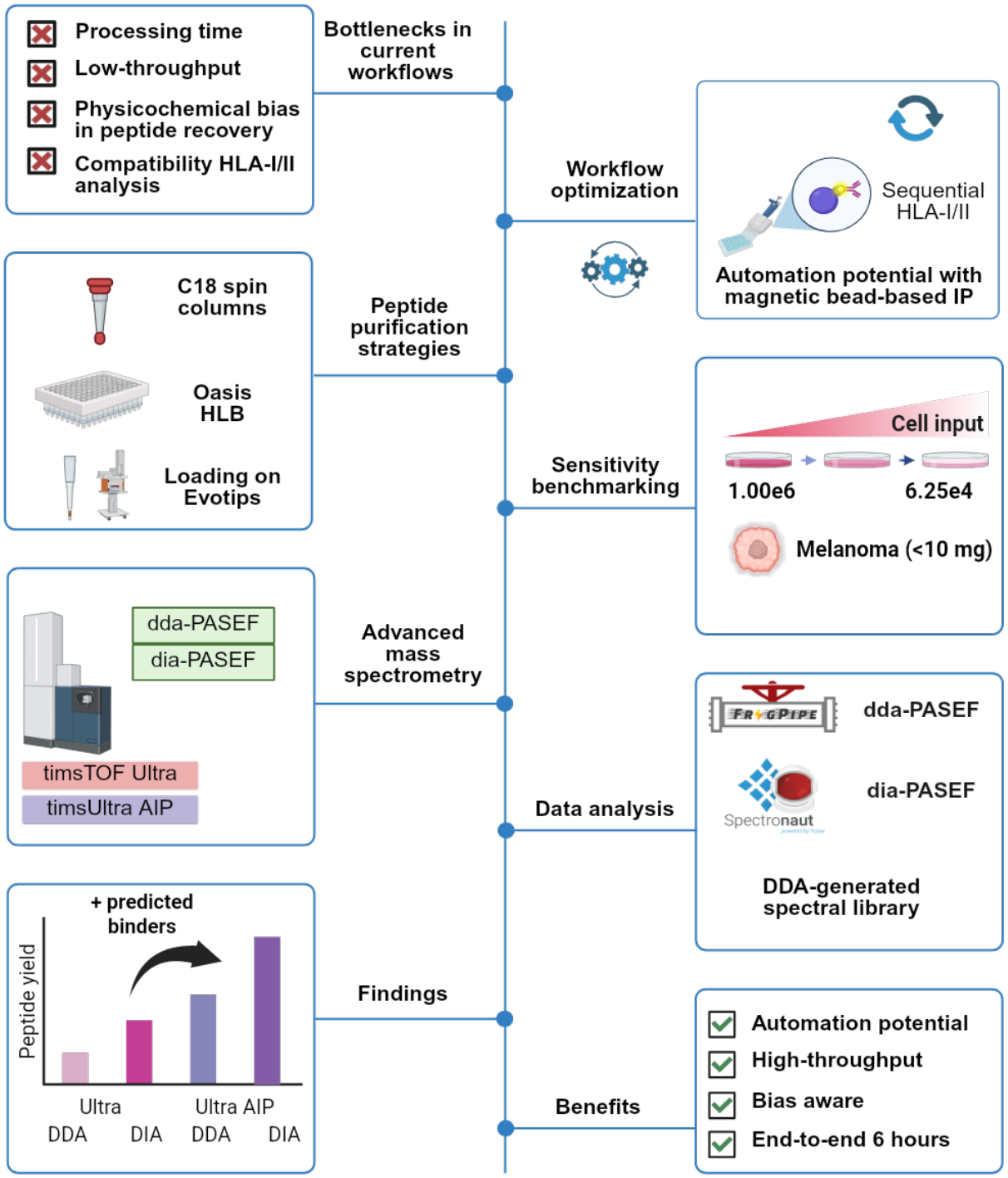

## Introduction

Understanding how antigens are processed and presented by human leukocyte antigen (HLA) molecules is crucial for gaining deeper insight into adaptive immune surveillance. The peptides presented by HLA molecules, collectively known as the immunopeptidome, are recognized by T cells via their T cell receptors (TCRs), which can trigger an adaptive immune response. There are two distinct HLA classes, class I (HLA-I) and class II (HLA-II), which are recognized by CD8^+^ and CD4^+^ T cells, respectively^1,2^. Identifying HLA-presented peptides, or immunopeptides, is therefore essential for uncovering novel immunotherapy targets. The HLA locus is the most polymorphic locus in the human genome, with several thousand class I alleles described to date^3–5^. Most of this polymorphism is concentrated in the peptide-binding groove, which alters the shape and chemistry of its binding pockets. Because peptides bind through anchor and sub-anchor residues complementary to these pockets, each allele defines its own binding motif, producing repertoires of considerable chemical and biological diversity across individuals^6–8^.

The complexity of HLA class II ligands is further compounded by the cis- and trans-pairing of polymorphic α and β chains, which increases the number of distinct heterodimers expressed per individual. In addition, HLA-II molecules have an open-ended binding groove that accommodates nested ligands of 12–25 residues. Together, these factors make the chemical space more challenging than that for HLA class I ^3,5,9,10^.

Mass spectrometry (MS)-based immunopeptidomics is currently the only technique that enables the direct, large-scale identification of thousands of HLA-I and -II peptides per sample^11–13^. HLA-bound peptides are typically isolated by immunoaffinity purification (IP) from cells, organoids, or clinical specimens, with sequential IP enabling recovery of both class I and class II complexes^14–16^. After extensive washing, the peptides are eluted from the HLA complexes and further cleaned up before liquid chromatography tandem mass spectrometry (LC-MS/MS) analysis^11,17^.

Despite recent advances, immunopeptidomics methodologies are still perceived as labor-intensive, involving many handling steps even during reagent preparation, such as covalent binding of antibodies (Abs) to a solid support, steps that limit analysis speed, throughput, and sensitivity^11,12^. These workflows come at a substantial time cost, with bench-to-instrument turnaround commonly measured in days, especially when sequential class I and II analysis is performed^18,19^.

An optimal HLA-ligandome workflow requires speed, immunopeptidome depth, and specificity. However, especially for clinical applications where the aim is to find the classic disease-specific “needle in the haystack”, detection should ideally also be unbiased. Such bias may stem from HLA allotype-specific peptide characteristics, including physicochemical properties (e.g., hydrophobicity, solubility, charge state, and length) that affect behavior during liquid chromatography (LC), ionization, and tandem mass spectrometry (MS/MS), as well as from sample preparation itself, through reagents and materials used during the IP and subsequent peptide cleanup^18,20–25^.

Recently, optimized mild acid elution (MAE) workflows have emerged as an IP-free alternative using mild acids (pH 3–3.3) to dissociate immunopeptides directly from HLA class I complexes before purification and LC-MS/MS analysis^26–29^. Although MAE increases sensitivity and reduces sample handling and analysis time, it remains compatible only with live cells or cells dissociated from cryopreserved tissue, and its mild acid conditions, chosen to preserve cell integrity, yield poor recovery of HLA-II immunopeptides^19^. Both IP-based and MAE workflows require desalting and purification. These steps often limit throughput and sensitivity and, depending on the method of choice, can introduce biases in the HLA-bound repertoires that reflect peptide physicochemical properties^14^. Moreover, given their broader length distribution and chemical diversity, class II ligands warrant particular attention during purification. Sample preparation should be coupled with fine-tuned mass spectrometry (MS) strategies to enhance detection of novel disease-specific peptides that can be further characterized and validated. Newly released MS platforms such as the dual-analyzer Orbitrap Astral mass spectrometer and the ZenoTOF have substantially increased immunopeptidome detection through enhanced speed, sensitivity, and flexibility, combined with high-resolution, accurate mass analysis^26–29^. Similarly, trapped ion mobility spectrometry (TIMS) coupled to time-of-flight (TOF) mass analyzers can distinguish multiply charged ion signals while maintaining the sensitivity and sequencing speed required^30–33^. Consistent with this, the timsTOF platform has been shown to improve sensitivity and enable the detection of a broad range of peptides in immunopeptidomics research^32,33^. The recently introduced timsUltra AIP incorporates a novel Athena Ion Processor (AIP) in conjunction with the TIMS. Like the timsTOF Ultra 2, it has a brighter source than its predecessor models; in addition, the AIP has been designed to increase fragment ion transmission from the collision cell to the TOF analyzer’s accelerator.

In this study, we show that streptavidin magnetic-bead-based protocols increase sensitivity and are amenable to automation^34–36^. Using a panel of model cell lines harboring diverse HLA allotypes, we benchmarked several purification and desalting methods to identify biases in the retention of HLA class I- and II-bound peptides and to select conditions compatible with a rapid, sensitive workflow. We also show that loading the acidic IP eluate directly onto Evotips, thereby removing processing steps, can improve recovery and speed, enabling end-to-end HLA-I and -II processing in approximately 6 hours. Peptide diversity and often limited sample availability, especially in clinical settings, demand fast and sensitive MS technologies.

We therefore evaluated and benchmarked the sensitivity of the optimized, accelerated methodology on the timsUltra AIP mass analyzer and compared its performance with its predecessor, timsTOF Ultra, using fine-tuned data-dependent acquisition (DDA) and data-independent acquisition (DIA)-PASEF strategies, focusing especially on very low-input samples, ranging from 1 million down to 62,000 cells. The workflow achieved considerable identification depth even at the lowest input: on the timsTOF Ultra, dda-PASEF identified approximately 2,000 HLA class I and 1,700 HLA-II peptides, and dia-PASEF increased the recovery of the predicted binders by up to 200%. This depth was further enhanced on the timsUltra AIP, which recovered up to 400% more predicted binders than the timsTOF Ultra at the lowest inputs, without loss of binding specificity, and improved spectral quality. Together, these gains extend the immunopeptidome accessible from minimal material and widen the pool of candidate targets for tumor antigen discovery.

## Experimental procedures

### Chemicals

Analytical ULC/MS-grade water, 0.1% formic acid (FA) in acetonitrile (ACN) and water, and 1-propanol were purchased from Biosolve B.V. (Valkenswaard, The Netherlands). ULC/MS-grade water was used to prepare all reagents for the entire immunopurification workflow. Acetic acid (100% glacial), used to elute the HLA complexes from the affinity beads, was obtained from Supelco (Darmstadt, Germany). Trifluoroacetic acid (TFA), iodoacetamide (IAA) and ethylenediaminetetraacetic acid (EDTA) were obtained from Sigma-Aldrich (Darmstadt, Germany). Phosphate-buffered saline (PBS) was obtained from Capricorn Scientific GmbH (Ebsdorfergrund, Germany) and used to prepare the biotinylated antibodies. 5 M sodium chloride and 1 M Tris (pH 8.0) were purchased from Invitrogen (Darmstadt, Germany).

### Reagents

Anti-pan HLA-I antibody (clone W6/32; BioLegend, San Diego, CA, USA) and HLA-II antibody (clone IVA12; Biointron, Shanghai, China) were used for immunopurifications. Both antibodies were biotinylated and coupled to MagReSyn Streptavidin beads obtained from ReSyn Biosciences (Edenvale, South Africa). N-hydroxysuccinimide-Biotin (NHS-Biotin) was obtained from Thermo Fisher Scientific (Waltham, MA, USA).

An indexed retention time (iRT) kit was obtained from Biognosys (Zurich, Switzerland) and spiked into the samples before injection.

For peptide purification, the Oasis HLB 96-well plate (30 µg sorbent per well) was obtained from Waters (Milford, MA, USA). The Pierce C18 spin columns were obtained from Thermo Fisher Scientific, while the Evotip Pure tips were obtained from Evosep (Odense, Denmark). A magnetic rack (Invitrogen) that accommodates 1.5 and 2 mL Eppendorf LoBind tubes (Hamburg, Germany) was used for the preparation of the magnetic beads, while an x96 Dual Ring Magnet, obtained from Permagen (Boston, MA, USA) and compatible with 96-well plates, was used for immunopurifications.

### Solution composition

Cell culture medium consisted of RPMI-1640 (Capricorn Scientific GmbH) supplemented with 10% fetal calf serum (FCS) and 1% penicillin-streptomycin, both from Gibco (Grand Island, NY, USA). 2x lysis buffer was composed of 1% IGEPAL CA-630 (Sigma-Aldrich), 300 mM sodium chloride, 100 mM Tris (pH 8.0), 0.2 mM IAA, and 1x cOmplete Mini EDTA-free protease inhibitor cocktail tablet per 10 mL from Roche (Darmstadt, Germany). For tissue lysis, two tablets were used in 10 mL, because more extracellular proteases are present. After immunopurification, the affinity beads were washed with four sequential solutions (W1-W4). W1 contained 50 mM Tris (pH 8.0), 150 mM NaCl, and 5 mM EDTA. W2 contained 50 mM Tris and 150 mM NaCl, while W3 contained 50 mM Tris and 450 mM NaCl. Lastly, W4 contained 50 mM Tris.

### Cell lines

HLA-bound peptides were derived from the JY and GR cell lines, two Epstein-Barr virus (EBV) -immortalized lymphoblastoid cell lines. JY was obtained from ATCC (Manassas, VA, USA), while GR was kindly gifted by the National Institute for Public Health and Environment (RIVM). These two cell lines together represent a wide range of HLA class I and II allotypes common in the Western population and therefore cover a broad range of peptide binding motifs (Fig. S1) ^37^. Both cell lines were cultured in cell culture medium at 37°C, 5% CO_2_. A total of 5.0e7 cells were seeded in a 100M GREX bioreactor obtained from Wilson Wolf (New Brighton, MN, USA) in 1 L of cell culture medium and expanded for 10 days before harvesting. Dry pellets were stored at −80°C until further processing.

### Antibody-to-bead coupling

The anti-pan HLA-I/II antibodies were biotinylated to enable capture on the streptavidin-conjugated magnetic beads. The antibodies were incubated with a 20-fold molar excess of NHS-Biotin, to maximize biotinylation, for 1 hour at 4°C with shaking at 2000 rpm in an Eppendorf Thermomixer, following the manufacturer’s instructions. Unbound biotin was then removed using Cytiva PD-10 G-10 columns (Marlborough, MA, USA) following the manufacturer’s instructions. The column was washed four times with PBS, then the biotinylated antibody (Bio-Ab) was loaded onto the column and eluted with PBS. Bio-Ab concentration was determined on a NanoDrop One Spectrophotometer (Thermo Fisher Scientific). MagReSyn streptavidin beads were washed three times with PBS and incubated with Bio-Ab at 120 µg per mg of beads for 1 hour at 4°C and 2000 rpm in an Eppendorf ThermoMixer. A ratio of 120 of Bio-Ab per mg of beads was used. The beads were then collected on a magnetic rack, the unbound antibody solution was removed, and the beads were washed once more with PBS and stored at 4°C until use.

### Enrichment of HLA-I and II peptides

Dry cell pellets were resuspended in 2x lysis buffer and sonicated briefly using a Bioruptor Plus from Diagenode (Liege, Belgium). After incubation and centrifugation to remove cell debris, the cell lysate was diluted to 1x lysis buffer concentration (0.5% IGEPAL) with 50 mM Tris. Both HLA complexes were isolated by affinity purification using Bio-Ab beads linked to either an anti-pan HLA-I or -II antibody. They were then incubated with the affinity beads for 1.5 hours at 4 °C in a LoBind 96-well plate at 2000 rpm in a ThermoMixer. Exact volumes and conditions tested across experiments can be found in Document S2. The HLA-I-depleted lysate was then used for HLA-II immunopurification. After immunopurification, the beads were washed sequentially with wash solutions W1-W4, and the HLA complexes were eluted with 10% (v/v) acetic acid. Peptides were purified as described below and eluted with either 25% (HLA-I) ACN or 32% (HLA-II) ACN in 0.1% TFA in water (v/v). The final peptides were then dried using an Eppendorf SpeedVac (Hamburg, Germany).

Tissues were kept on dry ice to prevent premature thawing. They were first pulverized using a CP02 cryoPREP automated dry pulverizer from Covaris (Woburn, MA, USA). Melanoma tissues were obtained from Geneticist Inc. (Glendale, CA, USA), and all samples and clinical data were obtained with informed consent from patients at Kharkiv National Medical University. The procedures were performed in accordance with ethics committee regulations, International Council for Harmonization (ICH) Good Clinical Practice (GCP) requirements, and Ukrainian law. Approximately 10 mg of melanoma tissue was processed with 25 µL of 2x lysis buffer. The immunopurification protocol was as described for the cells; however, after centrifugation to remove debris, the lysate was first precleared using Sepharose Protein A beads, which were incubated for 10 minutes at 2000 rpm on a ThermoMixer. The plate was then centrifuged, and the supernatant was collected and diluted 1:1 with 50 mM Tris. The diluted supernatant was then further processed as described above.

### Peptide purification and desalting methods

#### C18 spin column and Oasis HLB workflow

The peptide purification workflow was identical for the C18 spin columns and Oasis HLB, except for the preconditioning solvent. Both the C18 spin columns and Oasis HLB SPE were preconditioned twice with 50% ACN and 100% ACN, respectively, using volumes according to the manufacturer’s instructions. Both sorbents were then washed twice with 0.1% (v/v) TFA followed by two sequential sample-loading steps. Two additional washes with 0.1% TFA were performed, after which the HLA-I and HLA-II peptides were eluted with their respective elution buffers and dried before loading onto the Evotip Pure tips for injection.

#### Evosep purification workflow

To run the samples on the Evosep One LC (Odense, Denmark), the samples were first resuspended in 20 µL of 0.1% FA (solvent A) and sonicated for 10 minutes in an ultrasonic bath. The samples were then spiked with 0.2 injection equivalents (IE) of the iRT kit. The Evotips were first wetted using 0.1% FA in ACN (solvent B) and then spun down at 800 rcf for 60 seconds. The tips were then preconditioned by soaking them in isopropanol until the resin in the tip was pale white, as recommended by the manufacturer. Solvent A was then passed through the tips, followed by sample loading. To prevent the resin from drying out, 100 μL of solvent A was loaded. Alternatively, for direct acidic elution loading, instead of drying and resuspending the sample in solvent A, the acidic eluate was loaded onto the Evotip Pure tips. The tips were then ready for LC-MS/MS analysis.

### Liquid chromatography tandem mass spectrometry analysis

#### timsTOF Ultra or timsUltra AIP coupled to Evosep One

Samples were analyzed by LC-MS/MS utilizing an Evosep One LC coupled to either a timsTOF Ultra (Bruker Daltonics, Bremen, Germany) equipped with a CaptiveSpray Ultra ion source or a timsUltra AIP equipped with a CaptiveSpray Ultra 2 ion source. An Ion Opticks C18 analytical column (15 cm × 0.0075 cm inner diameter; particle size 1.7 µm) with an integrated emitter was coupled to the Evosep One. Immunopeptidomes were separated using the Whisper Zoom 40 SPD or 20 SPD method (See Document S2) at a flow rate of 250 nL/min, with a column temperature of 50°C. Solvent A contained 0.1% formic acid in water (v/v), and solvent B contained 0.1% formic acid in ACN.

Ion mobility separation of HLA-I immunopeptides was achieved using a fourth-generation TIMS XR cell with a ramp time of 100 ms, while operating in dda-PASEF mode, which used collision-induced dissociation (CID), allowing a charge state between 1-3+, with an m/z range of 350-1500 and an ion mobility range of 0.64-1.60 V*s/cm2. For HLA-II, a dda-PASEF method with a ramp time of 200 ms and an ion mobility range of 0.65-1.45 V*s/cm2 with an m/z range of 100-1700 was applied. For both HLA-I and -II on the timsTOF Ultra, the transfer time was set at 60 µs and the pre-pulse storage at 12 µs. The Collision RF for both MS and MS/MS was set at 1500 Vpp with a Collision Energy Offset at 10 eV.

On the timsUltra AIP, for both HLA-I and HLA-II, optimal MS full scan ion transfer was achieved using an AIP lens profile of 800 Vpp with a slope of 30 Vpp and storage time ramping of 18 µs – 24 µs (from 1.0 – 1.4 V*s/cm2) with a collision RF of 1800 Vpp to focus on the peptide precursor region. For MS/MS, the lens profile of 800 Vpp with a slope of 25 Vpp and a fixed storage time of 15 µs was applied, focusing also on the lower m/z range. The remainder of the settings were kept the same as specified for the timsTOF Ultra.

For the dia-PASEF methods, the main parameters were kept consistent with DDA methods for both instruments, while the window width was calculated using py_diAID across a wide range of class I and II files^38^. Five and six DIA windows were set up for HLA-I and HLA-II, respectively. The remaining parameters for both HLA-I and HLA-II dda- and dia-PASEF were kept as in the respective default Bruker immunopeptidomics methods. For both HLA-I and HLA-II, exact MS polygon for DDA acquisition and DIA window schemes are provided in Document S3.

### Data analysis

The raw dda-PASEF MS data files were all processed with FragPipe v24.0. The search was performed against the human proteome (UP000005640, containing 41,194 proteins, of which 50% are decoy entries. Precursor ion and fragment mass tolerances were set to 20 ppm. The Nonspecific HLA workflow was applied, and in addition to default modifications, carbamidomethyl was included as a variable modification. The peptide mass range was set to 700-1600 for HLA-I and 800-3500 for HLA-II; peptide lengths of 8-15 amino acids were applied for HLA-I immunopeptidomes and 8-25 amino acids for HLA-II. All data were filtered with a stringent FDR<1% cutoff at both the PSM and peptide levels. MS1 quant was applied, but match between runs (MBR) and normalization between runs were disabled. For the rescoring, the Prosit 2023 timsTOF model was applied^39^. Minimum identification probability was set to 0.9. As for dia-PASEF, all raw MS data files were processed using Spectronaut 21 (Biognosys). Libraries specific to JY and GR HLA-I and -II were generated from DDA measurements of both the timsTOF Ultra and timsUltra AIP using Spectromine 6 and then used to search the corresponding DIA files measured by both instruments. Generic parameters such as m/z range and peptide length matched those described for FragPipe DDA searches, with a precursor q-value cut-off of 0.01. Exact outputs of both FragPipe and Spectronaut can be found in Tables S4-9.

For immunopurifications in cell lines and tissues, binding predictions for HLA-I and -II alleles were performed using NetMHCpan 4.2 or NetMHCIIpan 4.3, and peptides were considered binders when the elution ligand (EL) %Rank<2^40^. The alleles used are listed in Figure S1, which were obtained from MHCmotifAtlas^41^. BioRender was used to visualize the overall method and experimental overview schematics.

Data analysis and visualization were performed in R (v4.5.2) using RStudio with the following packages: dplyr, stringr, tidyr, ggplot2, ComplexUpset, ragg, ggsignif. R was used to calculate the mean Kyte-Doolittle hydropathy (GRAVY) per peptide; the overall mean was calculated, and a pairwise Welch t-test was performed. If p < 0.05, the difference was deemed significant^42,43^. A GRAVY score below 0 indicates sequence hydrophilicity, while a score above 0 indicates hydrophobicity.

Based on the HLA expression of the JY and GR cell lines, the ligands associated with those allotypes were extracted from MHCmotifAtlas.org and GRAVY scores were calculated for each subset utilizing R. The mean GRAVY score and motifs are shown in Figure S1.

Motif deconvolution of the purification-specific peptide sequences was performed using Two-Sample Logo with the binomial t-test (twosamplelogo.org^44,45^). Residues were shown if p-value < 0.05.

Identified antigens for the melanoma tissue samples were matched against the following databases: the CTDatabase from CTpedia and caATLAS (downloaded from http://www.cta.lncc.br and https://www.zhang-lab.org/caatlas/)^46^. The TAA caATLAS database was filtered for melanoma-specific antigens, while all CTs were kept as the original list. All peptides’ genes from the two melanoma samples were mapped to the compiled list of antigens, peptide sequences and patient IDs were extracted. HLA binding specificity was predicted for each peptide using NetMHCpan 4.2 (Strong binders (SB); %Rank <0.5, weak binders (WB); %Rank <2). Analysis was performed on sequences that confidently mapped to one gene; sequences multi-mapped to more than two genes were excluded. The full overview can be found in Table S10.

## Results

### Establishing a one-day sequential immunopeptidomics HLA class I and II methodology maximizing peptide yield and specificity on the timsTOF Ultra

Current IP-based workflows are labor-intensive, have limited sensitivity for low starting sample amounts, and require multi-day preparation for both HLA-I and HLA-II analysis. We addressed these bottlenecks by adopting a streptavidin-conjugated magnetic bead-based (MB-based) workflow, which eliminates the need for cross-linking, increases throughput, and enables easy-to-implement automation and miniaturization, aided by the smaller particle size (5-10 µm compared to 45-165 µm of Sepharose beads)^12,23,25^. In the streptavidin-based workflow, antibodies (Ab) are first biotinylated and then coupled to the beads in a 1-hour reaction, taking advantage of the high affinity between streptavidin and biotin^34^.

While optimal conditions for Sepharose-based beads are well established, streptavidin-conjugated magnetic beads require step-by-step optimization of key parameters, including Ab-to-bead ratio, lysate-to-bead volume ratio, and incubation time, particularly for low-input samples.

We systematically evaluated these parameters and their effects on peptide yield, processing speed, and sensitivity using the JY cell line, a well-known line widely used to optimize workflows in immunopeptidomics laboratories^47–49^.

We first determined the optimal antibody-to-bead ratio to be 120 µg per mg of beads (data not shown). We then optimized the ratio between magnetic beads and cell lysate to maximize peptide yields and found negligible differences between 1:1.5 and 1:1 ratios in yield and purity for both HLA class I and II immunopeptidomes (Fig. S2A-D). A 1:1 ratio was selected because it keeps the combined bead and lysate volume within the working capacity of a 96-well plate (Fig. S2A, S2C; see Document S2).

Lastly, we aimed to accelerate processing speed enabling same-day HLA class I and II immunopurification without compromising sensitivity in low-input samples. To this end, we compared incubation times of 1.5, 3, and 6 hours for both HLA-I and HLA-II (Fig. S2E-H). Overall, incubation time had little effect on yields and specificity for both HLA class I and II, indicating that the capture plateau can be reached in short timeframes with smaller particles for low-input samples (Fig. S2E, S2G). For HLA-I, mean peptide yields ranged from approximately 7,500 to 8,500 peptides, with 81-83% specificity across the tested incubation times (Fig. S2E). For HLA-II, mean yields ranged from approximately 9,500 to 10,500 unique peptides, with specificity between 54 and 57% (Fig. S2G).

Therefore, a 1.5-hour incubation was selected as optimal, as it preserved sensitivity and specificity while minimizing processing time, enabling sequential HLA class I and II analysis within 4 hours and an end-to-end preparation time of approximately 6 hours, which can be done within the same working day.

### Revealing trade-offs between yield, throughput, and HLA allele biases across purification strategies measured with the timsTOF Ultra

The purification method used can substantially impact both the physicochemical properties of the recovered HLA class I and II immunopeptidomes and the overall throughput, depending on resin composition and purification format^18,19^. C18 solid-phase extraction (SPE) remains one of the most widely used purification steps in immunopeptidomics. It separates HLA-bound peptides from the larger proteins based on their hydrophobicity prior to LC-MS analysis^11,19,21,25,50^. Here, we compared three purification strategies also based on hydrophobicity, including a newly adopted workflow: (1) C18 SPE spin columns, a centrifuge-compatible format with a hydrophobic sorbent; (2) Oasis HLB SPE in a 96-well plate, with a mixed lipophilic–hydrophilic sorbent; and (3) the new strategy which uses direct loading of the acetic acid elution onto C18-based Evotips aimed at reducing purification steps, increasing recovery, and throughput (Fig. 1).

**Figure 1.**
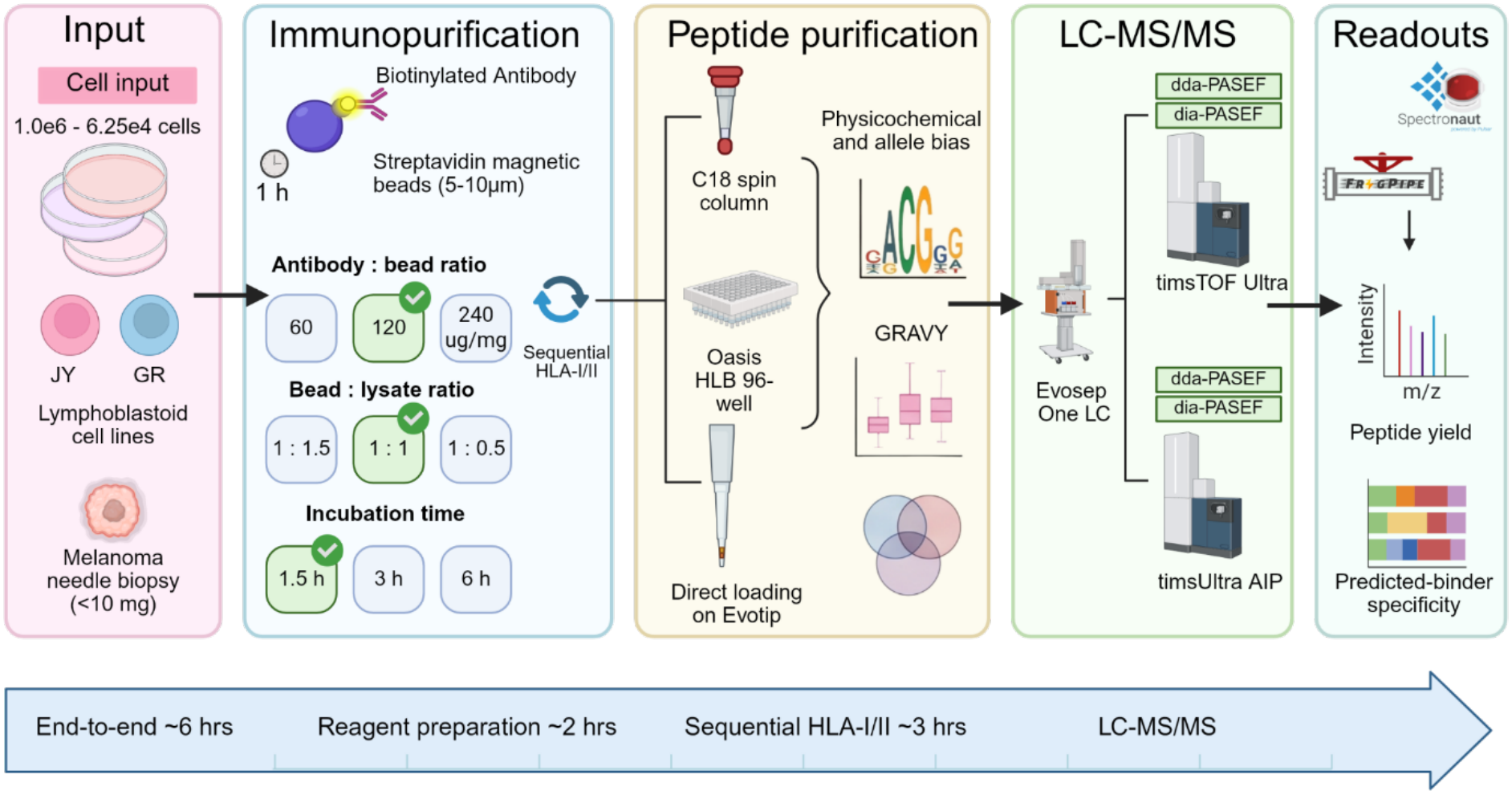
Overview of magnetic bead-based methodology optimization and experimental analyses. Input: HLA-bound peptides were purified from EBV-immortalized cell lines JY and GR, titrated from 1.0e6-6.25e4 cells, and from biopsy-sized melanoma tissues. **Immunopurification:** anti-pan HLA-I and HLA-II antibodies were biotinylated and coupled to streptavidin-conjugated magnetic beads in a 1-hour reaction, enabling sequential capture of HLA-I and HLA-II complexes. Three parameters were tested: antibody-to-bead ratio (data not shown), bead-lysate ratio, and incubation time of immunopurification of HLA-I and HLA-II immunopeptides. Peptide purification: acidic eluate of immunopeptides was desalted using either C18 spin columns, an Oasis HLB SPE plate, or directly loaded onto the Evotip Pure tips prior to injection on the Evosep One LC. Analysis was based on GRAVY scores, peptide yield, physicochemical properties and allele bias. **LC-MS/MS:** We evaluated limits of sensitivity on both the timsTOF Ultra and timsUltra AIP mass analyzers, using both dda- and dia-PASEF acquisition. **Readouts:** FragPipe v24 (DDA) and Spectronaut 21 (DIA) were used for data deconvolution and analysis, and the data was evaluated based on peptide yield and predicted binder specificity (NetMHCpan 4.2, NetMHCIIpan 4.3). Figure created with BioRender.

Beyond their different formats and high-throughput potential, these three approaches also differ in overall procedures and packed materials, which may introduce recovery biases. Evotips have been widely used in immunopeptidomics following another purification step, such as C18 or molecular weight cut-off filters prior to loading and further desalting onto the Evosep One LC system^11,19,50,51^. Here we introduced a novel strategy based on the hypothesis that, for low sample inputs, samples could be loaded directly onto tips right after acidic elution from the IP^52^. We reasoned that since acetic acid works well as an ion-pairing agent for loading onto C18 packed tips and in the current setting, only approximately 50% acetonitrile (ACN) is used to elute peptides from the tips to the analytical column, allowing recovery of even the most hydrophobic peptides while retaining β2 microglobulin and HLA molecules, along with other large and hydrophobic contaminants on the tip^53^. Additionally, direct loading onto the Evotip bypasses the drying and resuspension step required by the other purification methods, reducing the processing time, increasing the throughput potential, and enabling same-day sequential HLA class I and II processing, from sample preparation to LC-MS/MS analysis, in approximately 6 hours total (Fig. 1). To capture a broad range of HLA allele-associated physicochemical properties, we applied all three methods to two cell lines, JY and GR, for both HLA class I and II in duplicate analysis (Fig. 2, JY; Fig. S3, GR). As hypothesized, direct loading onto Evotips showed high recovery efficiency for both HLA class I and II, and this was particularly evident for class II (HLA-I; Fig. 2A, Fig. S3A, Fig. S4A, S5A, HLA-II; Fig. 2B, Fig. S3B, Fig. S4B, Fig. S5B).

**Figure 2.**
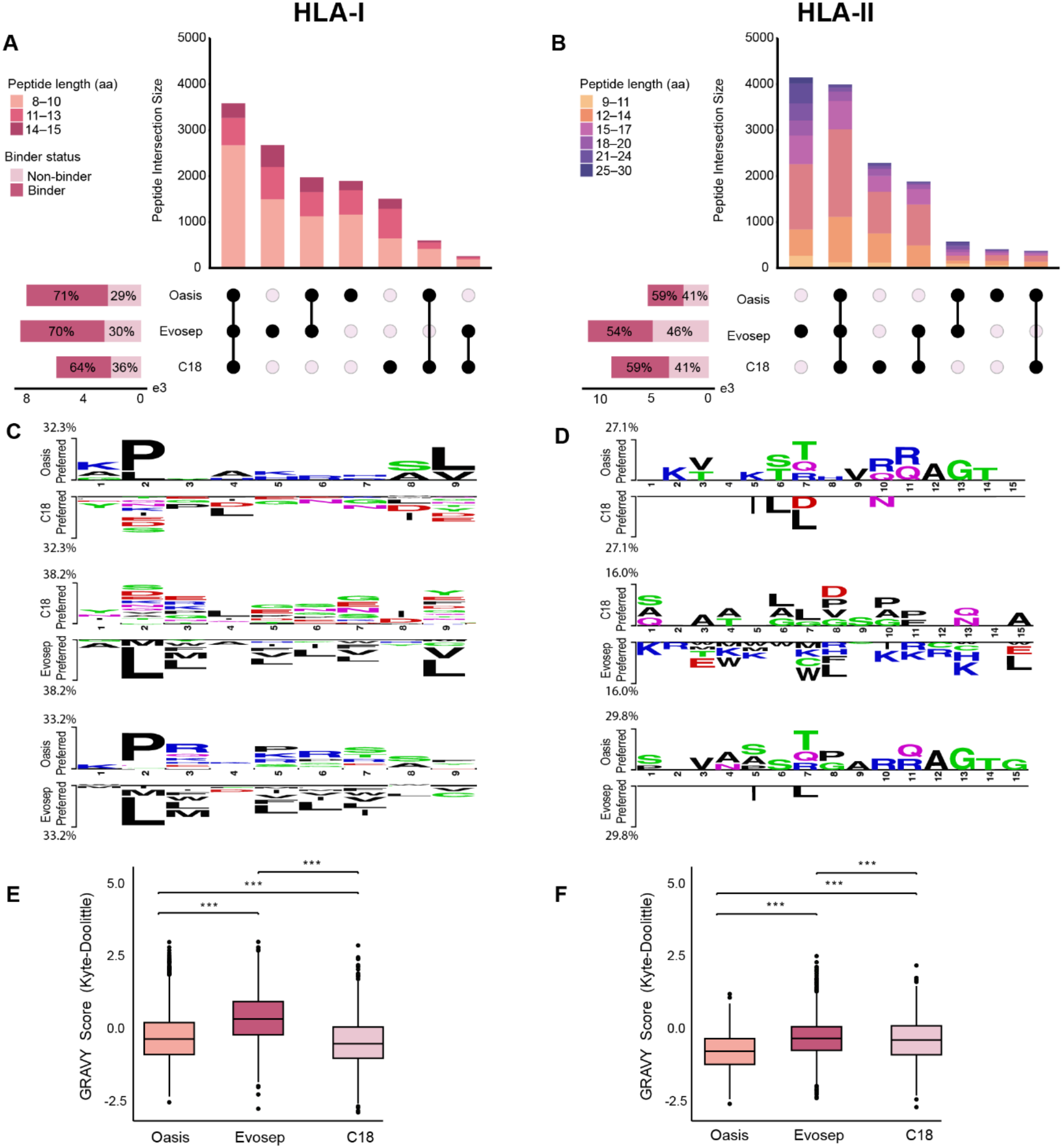
Purification strategy introduces bias in the physicochemical properties of the recovered JY HLA-I and -II immunopeptidome. **(A)** UpSet plot showing the overlap of identified peptides across the three purification methods (C18, Oasis, Evosep), grouped by peptide length, with predicted binder frequencies (NetMHCpan 4.2, %Rank < 2) shown as percentages, for HLA-I- and **(B)** HLA-II-bound peptide from the JY cell line. **(C)** Display of overrepresented amino acids among peptides unique to the purification method. The top and bottom motifs show the enriched motifs for peptides unique to each purification method, which were generated with Two Sample Logo, and underwent binomial t test (p < 0.05), for HLA-I and **(D)** HLA-II. **(E)** Mean GRAVY index score (Kyte-Doolittle) for peptides unique to each purification approach, shown as box and whisker plots; significance was assessed by pairwise Welch t-test (p < 0.05), for HLA-I and **(F)** HLA-II immunopeptidomes.

For HLA class I analysis of cell lines, direct Evotip loading yielded the highest combination of peptide identifications and specificity (JY: 9,299 peptides, 70% predicted binders; GR: 7,911 peptides, 87% predicted binders), closely followed by Oasis HLB SPE (Fig. 2A and Fig. S3A, JY: 8,803 peptides, 71%; GR: 8,191 peptides, 79%). Motif analysis and GRAVY score distributions of purification-specific peptides confirmed that the Oasis enriched for sequences containing more hydrophilic amino acids, Evotip-specific sequences for hydrophobic residues, and C18-specific sequences showed a mild preference for both hydrophobic and acidic residues (Fig. 2C and E for JY and Fig. S3C and E for GR). In JY cells, direct loading on Evotip or Oasis gave an uneven distribution of uniquely identified predicted binders between HLA-A*02:01 and HLA-B*07:02, revealing a clear allele-dependent purification bias (Fig. S4C), whereas in GR, Evotip retained HLA binders more evenly across all expressed alleles (Fig. S5C). This is in line with calculated GRAVY scores for the ligands associated with those allotypes, available from MHCmotifAtlas^41^. Ligands associated with HLA-A*02:01 have a GRAVY score of 0.505, indicating strong hydrophobicity, while ligands associated with HLA-B*07:02 have a GRAVY score of - 0.211, which is more hydrophilic (Fig. S1). The GRAVY scores of the other alleles align with the bias observed in each purification type (Fig. S1, Fig. S4C-D, Fig. S5C-D).

We further tested the purification methods for HLA class II, expecting different biases than those observed in HLA class I datasets given the differences in ligand length and amino acid composition. As hypothesized, one-step Evotip purification largely outperformed both C18 and Oasis in JY and GR by retaining the majority of peptides (Fig. 2, JY; Fig. S3, GR).

Consistent with HLA class I findings, peptide intensity analysis further confirmed the superior recovery of the single-step Evotip purification, particularly for low-abundance HLA class II peptides, in both cell lines (Fig. S4B; JY, Fig. S5B; GR). Similarly, GRAVY scores showed that the one-step Evotip purification recovered more hydrophobic peptides, while Oasis-specific peptides were more hydrophilic (Fig. 2D, Fig. S3D). Once again, motif deconvolution aligned with these scores, with Oasis favoring hydrophilic residues relative to Evotip and C18, and in JY. Additionally, Evotip-specific class II peptides showed an enrichment for cysteine-containing peptides (Fig. 2D, Fig. S3D).

We further investigated the bias in purification methods by exploring the binding predictions to peptides uniquely identified by each method (Fig. S4D; JY, Fig. S5D; GR). In JY cells, predicted binders unique to C18 were enriched for HLA-DRB1*04:04 compared with both Evotip and Oasis (Fig. S4D). Predicted binders unique to Oasis were enriched for HLA-DRB1*13:01 and HLA-DPA1*01:03/DPB1*02:01 compared with the other two methods (Fig. S4D). In GR cells, Oasis-specific binders were again enriched for HLA-DRB1*13:01, whereas Evotip-specific binders were enriched for HLA-DRB1*15:01. These predictions are consistent with the motif deconvolution and with the corresponding ligands. GRAVY scores of the ligands reported for each allotype in the MHCmotifAtlas (MHCMotifatlas.org) were -0.812 for HLA-DRB1*13:01, -0.490 for HLA-DPA1*01:03/DPB1*02:01 and -0.358 for HLA-DRB1*15:01. All three repertoires are therefore predominantly hydrophilic, with HLA-DRB1*13:01 the most hydrophilic and HLA-DRB1*15:01 the least, mirroring the differences in their binding motifs (Fig. S1).

### Extending applications to melanoma needle biopsies on timsTOF Ultra

We next challenged the established methodology with tissues reflecting the size of needle biopsies (approximately 10 mg) from two melanoma tissues (2001_18T and 3216_16T, Fig. 3, Fig. S6, Table S10). Although direct loading onto Evotip may be applicable for needle biopsy-sized tissues, in the absence of extended testing, we conservatively purified the HLA-bound peptides using the Oasis platform. From samples 2001_18T and 3216_16T, we identified approximately 6,000 and 8,000 unique peptides, respectively, despite the limited tissue input (Fig. S6A). The peptides showed the expected HLA class I length distributions, and 40% and 57% were predicted to bind the patients’ respective alleles (Fig. S6B-C). Notably, even from such small amounts of tissue, we readily detected several potentially actionable antigen categories: melanocyte differentiation antigens, cancer-testis antigens, and other tumor-associated antigens (Fig. 3, Table S10). These included melanocyte differentiation antigens such as MLANA, PMEL, DCT and SLC45A2; cancer-testis antigens such as PRAME, ROPN1B, and PBK (Fig. 3A-B, Table S10). Several of these have already been explored clinically, with PRAME and MLANA among the best established^54–57^. Interestingly, multiple peptides from potential candidates, including ROPN1B, and the widely used target PRAME, were identified and predicted to bind the common alleles HLA-A*03:01, HLA-A*11:01, and HLA-A*02:01, respectively (Fig. 3).

**Figure 3.**
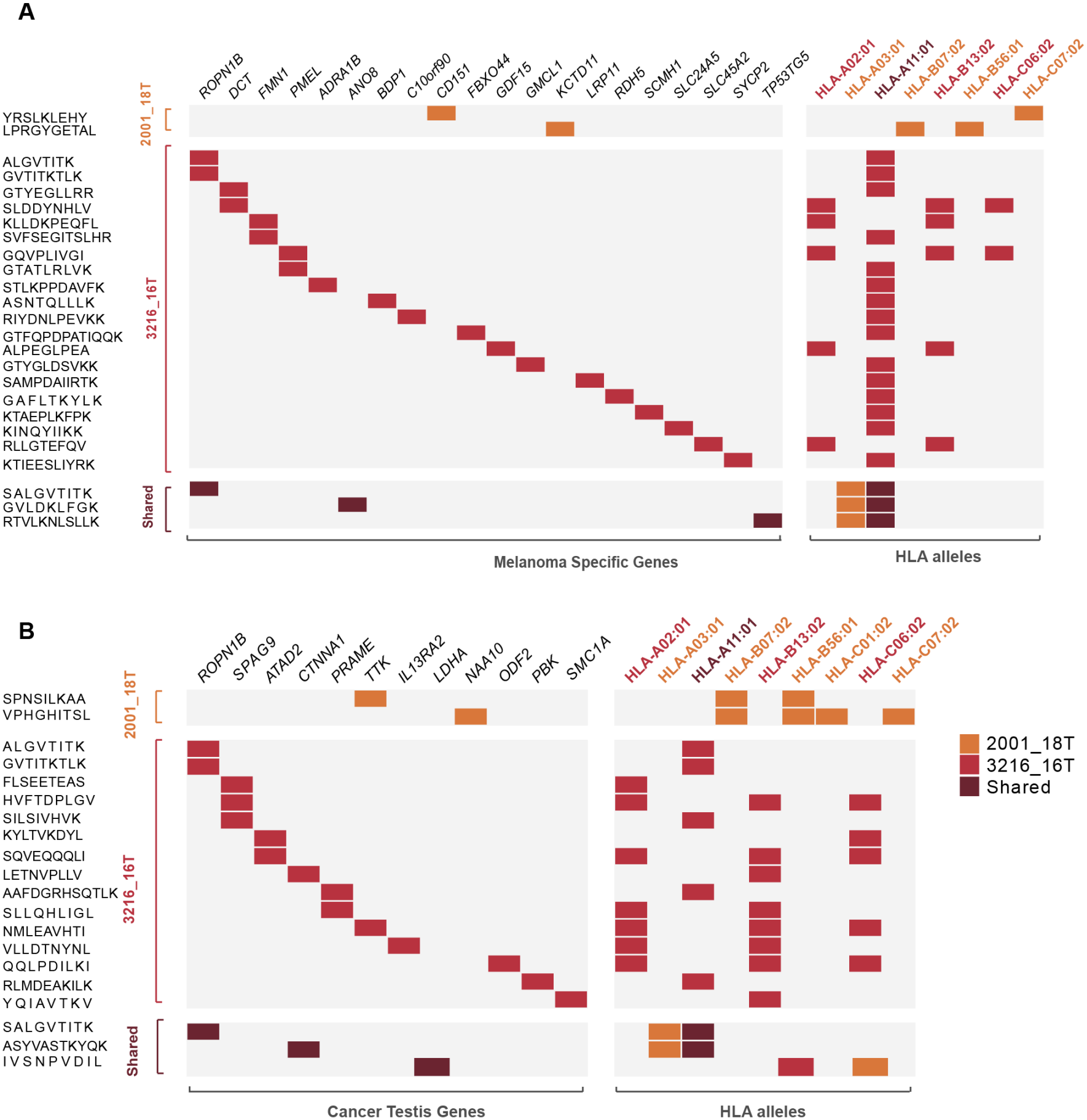
Detection of cancer-associated antigens in biopsy-sized melanoma tissues. **(A)** Identified peptides in patients 2001_18T and 3216_16T matched known cancer-testis antigens and cancer-associated antigens mapped from the CT database; caAtlas^46^. The right panel indicates the binding prediction against the expressed HLA-I alleles (NetMHCpan 4.2, %Rank < 2). **(B)** Identified peptides in patients 2001_18T and 3216_16T matched known melanoma-associated antigens mapped from the caAtlas and annotated as melanoma-specific. The right panel indicates the binding prediction against the expressed HLA-I alleles (NetMHCpan 4.2, %Rank < 2). See also Table S10.

### Utilizing fine-tuned dda- and dia-PASEF on the timsUltra AIP enhances sensitivity of the HLA-I and HLA-II immunopeptidome

Recent advances in mass spectrometry have removed several of the sensitivity constraints that historically hampered immunopeptidomics. Here, we set out to benchmark both instrumental and acquisition-level gains on the new timsUltra AIP side by side with its predecessor, timsTOF Ultra. Given the combination of the AIP and the brighter ion source, we expected a substantial gain in sensitivity especially for very low loads, and therefore we challenged the instrument with a cell range from 1×10⁶ down to 6.2×10⁴ in both JY and GR cell lines while using dda- and dia-PASEF (Fig. 4, JY; Fig. S7, GR). While DIA has become well adopted in proteomic workflows; its application to immunopeptidomics has remained challenging, largely because of computational bottlenecks arising from the non-tryptic nature of the HLA ligandome limiting the FDR control and accuracy^38,58–60^. Therefore, empirical DDA-derived library-based approaches have been the standard in the field and were applied in the DIA analysis^60,63^.

**Figure 4.**
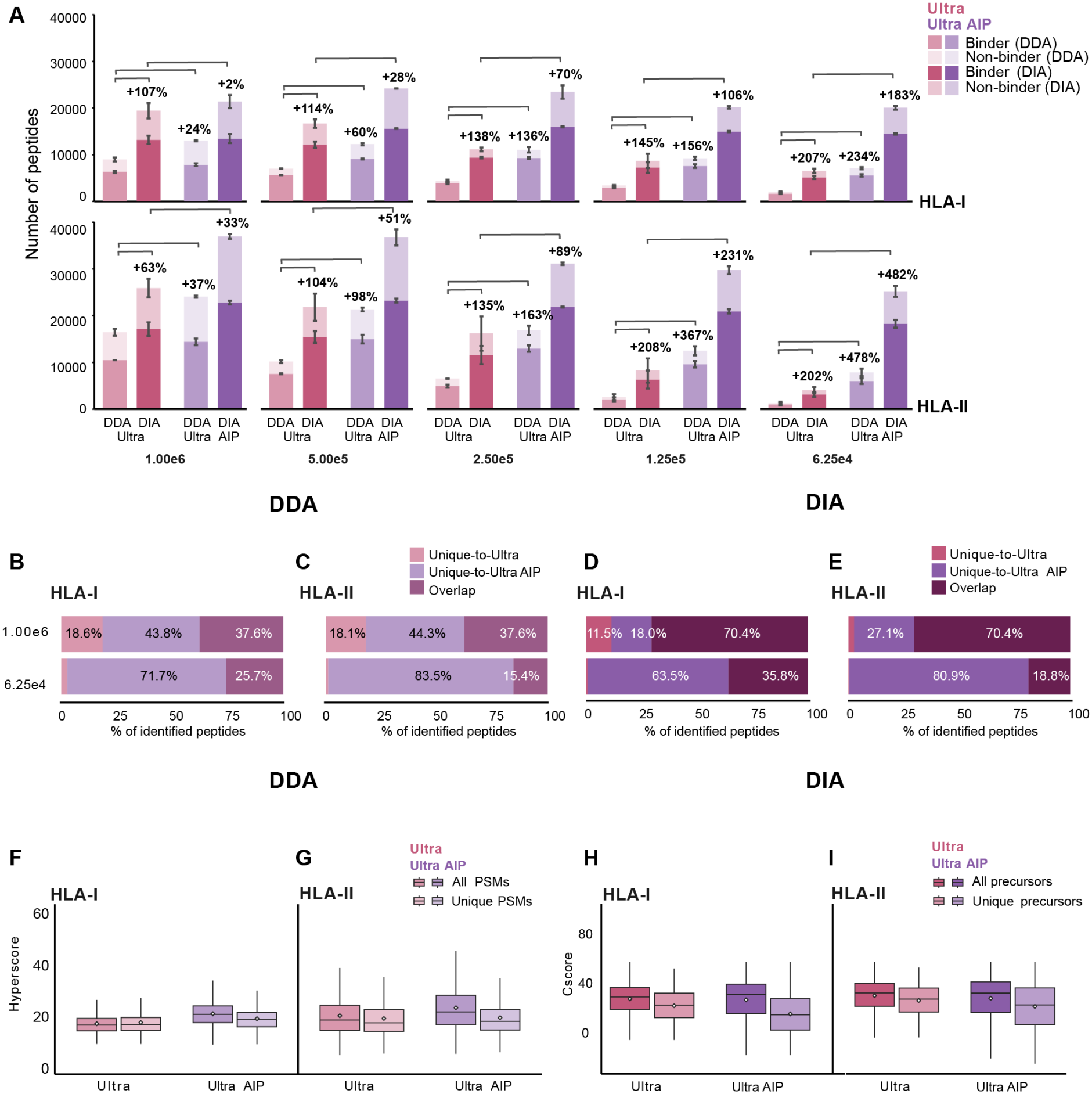
Enhanced sensitivity and recovery of HLA-I and HLA-II immunopeptidome utilizing fine-tuned dda- and dia-PASEF on the timsUltra AIP. **(A)** Mean±SD bar plots with binders and non-binders, with timsTOF Ultra and timsUltra AIP shown side by side in dda and dia for both JY HLA-I- (top) and HLA-II-bound immunopeptidomes (bottom). Labels above the bars represent the increase in predicted binders over timsUltra DIA over DDA, and timsUltra AIP over timsUltra. **(B)** Overlap between peptide identifications obtained on the timsTOF Ultra and timsUltra AIP, shown as the percentage of all peptides identified at a given input (1.0e6 and 6.25e4) for HLA-I and **(C)** HLA-II, acquired by dda-PASEF or dia-PASEF **(HLA-I; D, HLA-II; E)**. Each bar partitions to peptides into those identified uniquely on the timsTOF Ultra or on the timsUltra AIP and overlapping peptides. **(F)** Mean Hyperscore across all PSMs and unique to the instrument for pooled JY HLA-I- and **(G)** HLA-II-bound immunopeptidomes. **(H)** Mean Cscore across all Precursors and unique to the instrument for pooled JY HLA-I- and **(I)** HLA-II-bound immunopeptidomes.

On the timsTOF Ultra, dda-PASEF identified from approximately 9,000 down to 3,000 class I and 19,000 to 3,000 class II peptides from JY across the 1×10⁶ to 6.25×10⁴ input range (Fig. 4A). For GR, it identified 8,000 to 1,500 class I peptides (72 to 64% of predicted binders) and 16,000 to 1,700 class II peptides (73 to 84% of predicted binders) (Fig. S7A).

As expected, dia-PASEF increased the number of identified peptides predicted as binders throughout, and the gain grew as input decreased. For JY, the increase was 99 to 198% for class I and 63 to 202% for class II, and for GR it was 93 to 258% for class I and 62 to 186% for class II. Whereas dda-PASEF approached its detection limit at low input, dia-PASEF extended sensitivity without sacrificing specificity (Fig. 4A, Fig. S7A).

We next analyzed the same sample amounts, prepared on the same day with identical procedures, on the timsUltra AIP. Due to the expected increase in sensitivity of the timsUltra AIP, we opted to demonstrate that even with shorter gradients (i.e. 40 SPD method), the identification performance wouldn’t be compromised compared to the timsTOF Ultra. With dda-PASEF, recovery of predicted binders on the timsUltra AIP exceeded that of the timsTOF Ultra across the full input range: in JY by 25 to 245% for HLA-I and 37 to 478% for HLA-II (Fig. 4A), and in GR by 60 to 410% and 35 to 344%, respectively (Fig. S7A). These gains were achieved without any loss of specificity.

Across both acquisition modes, the timsUltra AIP displayed a substantial increase in identification rates compared with the timsTOF Ultra (Fig. 4B-E, JY; Fig. S7B-E, GR). At the lowest input with dda-PASEF, only 25% of JY HLA-I identifications were shared, with 72% unique to the AIP, and for JY HLA-II the overlap fell to 15%, with 84% unique to the AIP (Fig. 4B-C). dia-PASEF behaved comparably, with the AIP accounting for 64% of HLA-I and 83% of HLA-II identifications (Fig. 4D-E). GR followed the same trend, and as expected, the AIP advantage grew as input decreased (Fig. S7B-E).

The timsUltra AIP identified more predicted binders than the timsTOF Ultra (Fig. 4A) from the same cell inputs, and produced higher scores overall, indicating improved spectral quality. For peptides identified only on the AIP, mean hyperscores (FragPipe) and Cscores (Spectronaut) were comparable to those of the complete dataset, in both HLA class I and class II and in both DDA and DIA acquisition (Fig. 4F to I, Fig. S7F to I, Table S4-9).

Taken together, the timsUltra AIP delivers more HLA-specific identifications with improved spectral quality across both dda-PASEF and dia-PASEF analyses. Whereas the timsTOF Ultra reaches its lower limit of detection at an input of 62k cells, the AIP configuration extends that threshold further, and combining it with dia-PASEF extends it even further. This matters most for low-input material, where it widens the immunopeptidome repertoire accessible from minimal input.

## Discussion

The low abundance of HLA-bound peptides has long limited immunopeptidomics, with workflows requiring tens of millions cells and several days to profile class I and class II sequentially^11,13^. By redesigning sample preparation, purification and acquisition together, we show that this barrier can be lowered substantially. A streptavidin magnetic-bead workflow completes sequential HLA-I and HLA-II profiling in about 6 hours and, even with DDA, identifies up to 8,000 peptides from 62,000 cells. We demonstrate on the timsTOF Ultra that we can identify approximately 6,500-8000 peptides from biopsy-sized (approximately 10 mg) melanoma tissues. These include cancer-testis antigens such as PRAME (presented on HLA-A*02:01, HLA-A*11:01, HLA-B*13:02) and ROPN1B (presented on HLA-A*03:01 and HLA-A*11:01), demonstrating that tumor-restricted antigens are detectable from biopsy-scale material. The magnetic bead format is well suited for 96-well processing and automation, and a 1.5-hour incubation preserves yield and specificity, enabling same-day processing for both classes. A key finding is that peptide purification shapes which immunopeptides are observed. Direct loading onto Evotips, which reduces sample handling while avoiding drying, resuspension, and adsorption losses^52^, achieved the best recovery and HLA-binding specificity for both HLA class I and II peptides. The gain was particularly evident for low-abundance peptides (Fig. 2A, JY; Fig. S3A, GR), which is paramount for the identification of the classic ‘needle in the haystack’ therapeutic target. We speculate that this new approach could help break the barrier of sensitivity and throughput in the field. We also demonstrated that direct loading on the Evotip achieved the most balanced physicochemical recovery, whereas Oasis HLB and C18 skewed toward hydrophilic and hydrophobic peptides, respectively. These biases extended to individual HLA allotypes (for example, HLA-A*02:01 versus HLA-B*07:02 in class I, and HLA-DRB1*04:04, *13:01 and *15:01 in class II), so differences between cohorts or laboratories may reflect the purification route as much as biology. We therefore suggest treating purification as a controlled variable and reporting it alongside HLA typing.

In addition, we establish the enhanced analytical performance of the timsUltra AIP compared with its predecessor, timsTOF Ultra, for class I and II immunopeptidomics analysis, for both DDA and DIA. The AIP is designed to enhance sensitivity enabled by the tailored transfer-mass ranges, focusing on information-rich areas especially for limited sample amounts^64^. We highlight how technological leaps can complement the gains obtained with new enhanced biochemical protocols, opening new biological and clinical avenues. The timsUltra AIP increased the recovery of predicted binders by up to 423% over the timsTOF Ultra at very low input without loss of HLA-binding specificity. dia-PASEF added further benefit on both instruments, as all precursors within each isolation window are fragmented irrespective of intensity, and identification is independent of stochastic precursor selection, which becomes limiting as peptide abundance falls. Furthermore, as input decreased, DDA approached its detection limit, whereas DIA continued to recover low-abundance peptides. As the performance of the timsUltra AIP has not previously been reported, we benchmarked it against the timsTOF Ultra. Additionally, although dia-PASEF has been reported for HLA-I analysis, we applied it here to both HLA-I and HLA-II immunopeptides to serve as a benchmark for the immunopeptidomics field.

Overall, we showed that the combination of the gains in sample preparation, purification, mass spectrometry hardware and acquisition is complementary, and both are required to push the boundaries of sensitivity in immunopeptidomics needed for biological and clinical applications.

## Limitations

This study has several limitations. The cell lines used for the immunopurification are EBV-immortalized B lymphoblastoid B cell lines that express medium to high levels of both HLA class I and II complexes and are therefore not always representative of clinical samples, in which expression is more variable and often lower. However, the JY cell line is widely used in the immunopeptidomics field and can serve as a benchmarking reference for other laboratories. Additionally, although the samples were prepared at the same time for comparisons between the two timsTOF platforms, they were measured at different sites, on separate instrument units, and at different times. As such, the presented data may have been affected, to some degree, by basic performance differences between instruments.

The accelerated methodology, which loads the acetic acid eluate directly onto the Evotip, is readily applicable to cell lines with low sample input. Its performance in clinical samples and at inputs higher than 1 million cells has not yet been established. For tissues, we currently recommend additional purification beforehand, as the eluate could contain higher concentrations of HLAs, β2 microglobulin, and potentially other analytes such as lipids from tissues, which could compromise the chromatographic and analytical performance. In this work, we mainly focused on SPE-based strategies for purification and desalting, but other potentially high-throughput alternatives, such as molecular weight cutoff filters, are available and might show new benefits or help overcome some of the purification biases we have shown^11,21^.

Finally, we used a more conservative library-aided strategy to analyze DIA data. While this maximizes confidence in the reported identifications, it restricts identifications to precursors represented in the DDA libraries. Library-free approaches might allow additional identifications, but this needs further computational research to maintain a reliable FDR for immunopeptidome analysis, which fell outside the scope of the presented work.

## Supporting information

Experimental overview.

DDA polygons and DIA windows

Melanoma antigens matched to databases

## Acknowledgements

We thank Cécile van Els from the National Institute for Public Health and Environment (RIVM). for gifting the GR cell line to our lab. We thank Eric Spiering, Talitha de Hoop and colleagues at the HLA laboratory at University Medical Center Utrecht for providing four-digit HLA class I and II typing on the GR cell line and the melanoma tissue samples presented in this work.

This work is part of Oncode Accelerator Project that has received funding from the Dutch National Growth Fund (NGF) under grant number NGFOP2201. In addition, this project was (partly) made possible through National Roadmap for Large-Scale Research Infrastructure program PICTURE (184.2025.001, GrantID: https://doi.org/10.61686/ZETEE20536) of the Netherlands Organization for Scientific Research (NWO). The graphical abstract (https://BioRender.com/14fyrpj) and figure 1 (https://BioRender.com/49udixd) were created in BioRender. F.M. is licensed under CC BY 4.0.

## Author contributions

F. M., N.Ç., A. J. R. H., K. M., conceptualization; N.Ç., F. M., S. C., K. M., methodology; N.Ç., F. M., K. M., S. C., formal analysis; N.Ç., F. M., K. M., S. C., A. J. R. H., J. K., D. T., investigation; F. M., N.Ç., S. C., K. M., A. J. R. H., J. K., D. T., resources; N.Ç., F. M., S. C., K. M., data curation; N.Ç., F. M., writing–original draft; N.Ç., F. M., K. M., S. C., A. J. R. H., J. K., D. T., writing–review & editing; N. Ç., visualization; F. M., A. J. R. H., supervision; F. M., A. J. R. H., funding acquisition.

## Supplemental Information

Document S1. Supplementary figures S1-7

Document S2. Experimental overview.

Document S3. DDA polygons and DIA windows

Data S4. JY HLA-I workflow optimization Fragpipe output

Data S5. JY HLA-II workflow optimization Fragpipe output

Data S6. JY and GR HLA-I Dilution DDA Fragpipe output

Data S7. JY and GR HLA-II Dilution DDA Fragpipe output

Data S8. Melanoma Fragpipe output

Data S9. JY and GR DIA Spectronaut output HLA-I and HLA-II

Table S10. Melanoma antigens matched to databases

Files S4-9 are deposited in MassIVE.

## Data and code availability

The mass spectrometry immunopeptidomics data, spectral libraries, Spectronaut and Fragpipe outputs have been deposited in the MassIVE repository under the identifier MSV000104432.

## Generative AI statement

During the preparation of this work, the authors used Claude (Anthropic; Opus 5.5) to generate R scripts for data visualization and to proofread for grammatical errors. The authors reviewed and edited the output as needed and take full responsibility for the content of the published article.

## References

1. Rock, K.L., Reits, E., and Neefjes, J. (2016). Present Yourself! By MHC Class I and MHC Class II Molecules. Trends Immunol 37, 724–737. 10.1016/j.it.2016.08.010.

2. Arshad, S., Cameron, B., and Joglekar, A.V. (2025). Immunopeptidomics for autoimmunity: unlocking the chamber of immune secrets. npj Syst Biol Appl 11, 10. 10.1038/s41540-024-00482-x.

3. Robinson, J., Guethlein, L.A., Cereb, N., Yang, S.Y., Norman, P.J., Marsh, S.G.E., and Parham, P. (2017). Distinguishing functional polymorphism from random variation in the sequences of >10,000 HLA-A, -B and -C alleles. PLOS Genetics 13, e1006862. 10.1371/journal.pgen.1006862.

4. Shih, N.R., Nong, T., Murphey, C., Lopez-Cepero, M., Nickerson, P.W., Taupin, J., Devriese, M., Nilsson, J., Matignon, M.-B., Bray, R.A., et al. (2024). HLA class I peptide polymorphisms contribute to class II DQβ0603:DQα0103 antibody specificity. Nat Commun 15, 609. 10.1038/s41467-024-44912-0.

5. Osoegawa, K., Mallempati, K.C., Gangavarapu, S., Oki, A., Gendzekhadze, K., Marino, S.R., Brown, N.K., Bettinotti, M.P., Weimer, E.T., Montero-Martín, G., et al. (2019). HLA alleles and haplotypes observed in 263 US families. Human Immunology 80, 644–660. 10.1016/j.humimm.2019.05.018.

6. Crivello, P., Hetzel, M., Racle, J., Gfeller, D., Arrieta-Bolaños, E., and Fleischhauer, K. (2026). Peptide-binding motifs define the functional architecture of human leukocyte antigens. Genome Med 18, 178. 10.1186/s13073-026-01825-5.

7. Bassani-Sternberg, M., Chong, C., Guillaume, P., Solleder, M., Pak, H., Gannon, P.O., Kandalaft, L.E., Coukos, G., and Gfeller, D. (2017). Deciphering HLA-I motifs across HLA peptidomes improves neo-antigen predictions and identifies allostery regulating HLA specificity. PLoS Comput Biol 13, e1005725. 10.1371/journal.pcbi.1005725.

8. Bassani-Sternberg, M., and Gfeller, D. (2016). Unsupervised HLA Peptidome Deconvolution Improves Ligand Prediction Accuracy and Predicts Cooperative Effects in Peptide–HLA Interactions. J Immunol 197, 2492–2499. 10.4049/jimmunol.1600808.

9. Temme, S., Zacharias, M., Neumann, J., Wohlfromm, S., König, A., Temme, N., Springer, S., Trowsdale, J., and Koch, N. (2014). A Novel Family of Human Leukocyte Antigen Class II Receptors May Have Its Origin in Archaic Human Species. J Biol Chem 289, 639–653. 10.1074/jbc.M113.515767.

10. Nilsson, J.B., Kaabinejadian, S., Yari, H., Peters, B., Barra, C., Gragert, L., Hildebrand, W., and Nielsen, M. (2023). Machine learning reveals limited contribution of trans-only encoded variants to the HLA-DQ immunopeptidome. Commun Biol 6, 442. 10.1038/s42003-023-04749-7.

11. Purcell, A.W., Ramarathinam, S.H., and Ternette, N. (2019). Mass spectrometry–based identification of MHC-bound peptides for immunopeptidomics. Nat Protoc 14, 1687–1707. 10.1038/s41596-019-0133-y.

12. Arshad, S., Cameron, B., and Joglekar, A.V. (2025). Immunopeptidomics for autoimmunity: unlocking the chamber of immune secrets. npj Syst Biol Appl 11, 10. 10.1038/s41540-024-00482-x.

13. Faridi, P., Purcell, A.W., and Croft, N.P. (2018). In Immunopeptidomics We Need a Sniper Instead of a Shotgun. Proteomics 18, e1700464. 10.1002/pmic.201700464.

14. Newey, A., Griffiths, B., Michaux, J., Pak, H.S., Stevenson, B.J., Woolston, A., Semiannikova, M., Spain, G., Barber, L.J., Matthews, N., et al. (2019). Immunopeptidomics of colorectal cancer organoids reveals a sparse HLA class I neoantigen landscape and no increase in neoantigens with interferon or MEK-inhibitor treatment. J Immunother Cancer 7. 10.1186/s40425-019-0769-8.

15. Li, X., Pak, H.S., Huber, F., Michaux, J., Taillandier-Coindard, M., Altimiras, E.R., and Bassani-Sternberg, M. (2023). A microfluidics-enabled automated workflow of sample preparation for MS-based immunopeptidomics. Cell Reports Methods 3. 10.1016/j.crmeth.2023.100479.

16. Abelin, J.G., Bergstrom, E.J., Rivera, K.D., Taylor, H.B., Klaeger, S., Xu, C., Verzani, E.K., Jackson White, C., Woldemichael, H.B., Virshup, M., et al. (2023). Workflow enabling deepscale immunopeptidome, proteome, ubiquitylome, phosphoproteome, and acetylome analyses of sample-limited tissues. Nat Commun 14, 1851. 10.1038/s41467-023-37547-0.

17. Dudek, N.L., Croft, N.P., Schittenhelm, R.B., Ramarathinam, S.H., and Purcell, A.W. (2016). A Systems Approach to Understand Antigen Presentation and the Immune Response. In Proteomics in Systems Biology: Methods and Protocols, J. Reinders, ed. (Springer), pp. 189–209. 10.1007/978-1-4939-3341-9_14.

18. Wacker, M., Bauer, J., Wessling, L., Dubbelaar, M., Nelde, A., Rammensee, H.-G., and Walz, J.S. (2023). Immunoprecipitation methods impact the peptide repertoire in immunopeptidomics. Front Immunol 14, 1219720. 10.3389/fimmu.2023.1219720.

19. Kuznetsov, A., Voronina, A., Govorun, V., and Arapidi, G. (2020). Critical Review of Existing MHC I Immunopeptidome Isolation Methods. Molecules 25, 5409. 10.3390/molecules25225409.

20. Kessler, A.L., Fort, K.L., Resemann, H.C., Krüger, P., Wang, C., Koch, H., Hauschild, J.-P., Marino, F., and Heck, A.J.R. (2025). Increased EThcD Efficiency on the Hybrid Orbitrap Excedion Pro Mass Analyzer Extends the Depth in Identification and Sequence Coverage of HLA Class I Immunopeptidomes. Mol Cell Proteomics 24, 101049. 10.1016/j.mcpro.2025.101049.

21. Nicastri, A., Liao, H., Muller, J., Purcell, A.W., and Ternette, N. (2020). The Choice of HLA-Associated Peptide Enrichment and Purification Strategy Affects Peptide Yields and Creates a Bias in Detected Sequence Repertoire. PROTEOMICS 20, 1900401. 10.1002/pmic.201900401.

22. Demmers, L.C., Heck, A.J.R., and Wu, W. (2019). Pre-fractionation Extends but also Creates a Bias in the Detectable HLA Class Ι Ligandome. J Proteome Res 18, 1634–1643. 10.1021/acs.jproteome.8b00821.

23. Juanes-Velasco, P., Arias-Hidalgo, C., García-Vaquero, M.L., Sotolongo-Ravelo, J., Paíno, T., Lécrevisse, Q., Landeira-Viñuela, A., Góngora, R., Hernández, Á.-P., and Fuentes, M. (2024). Crucial Parameters for Immunopeptidome Characterization: A Systematic Evaluation. Int J Mol Sci 25, 9564. 10.3390/ijms25179564.

24. Partridge, T., Nicastri, A., Kliszczak, A.E., Yindom, L.-M., Kessler, B.M., Ternette, N., and Borrow, P. (2018). Discrimination Between Human Leukocyte Antigen Class I-Bound and Co-Purified HIV-Derived Peptides in Immunopeptidomics Workflows. Front Immunol 9, 912. 10.3389/fimmu.2018.00912.

25. Schumacher, F.-R., Delamarre, L., Jhunjhunwala, S., Modrusan, Z., Phung, Q.T., Elias, J.E., and Lill, J.R. (2017). Building proteomic tool boxes to monitor MHC class I and class II peptides. PROTEOMICS 17, 1600061. 10.1002/pmic.201600061.

26. Beyrle, J., Yamasaki, Y., Ford, M., Conche, C., Chen, Y., Arnold, A., Pecori, R., Distler, U., Gomez-Zepeda, D., and Tenzer, S. (2026). MAETi: Mild acid elution in a tip enables immunopeptidome profiling from 1E4 cells. Preprint at bioRxiv, 10.1101/2024.12.20.628848 https://doi.org/10.1101/2024.12.20.628848.

27. Bathini, M., Bocaniciu, D., Johnson, F.D., de Jong, R.C.P., Yu, F., Aloi, V.D., Kuiken, M.C., Mors, J.R., Giebel, L., Champagne, J., et al. (2026). MHC1-TIP enables single-tube multimodal immunopeptidome profiling and uncovers intratumoral heterogeneity in antigen presentation. Commun Biol 9, 296. 10.1038/s42003-026-09570-6.

28. Gul, A., Van Moortel, L., Willems, P., Aernout, I., Pedró-Cos, L., Ferrell, K.C., Boucher, K., Staes, A., Devos, S., Lentacker, I., et al. (2026). A Platform for High-throughput and Ultrasensitive Immunopeptidomics. Molecular & Cellular Proteomics 25, 101590. 10.1016/j.mcpro.2026.101590.

29. Chan, Q.W.T., Baker, T.C., Kuan, C.-W., Song, L., Yu, H., and Foster, L.J. (2025). Framework for analyzing MAE-derived immunopeptidomes from cell lines with shared HLA haplotypes. PLOS One 20, e0332950. 10.1371/journal.pone.0332950.

30. Meier, F., Beck, S., Grassl, N., Lubeck, M., Park, M.A., Raether, O., and Mann, M. (2015). Parallel Accumulation-Serial Fragmentation (PASEF): Multiplying Sequencing Speed and Sensitivity by Synchronized Scans in a Trapped Ion Mobility Device. J Proteome Res 14, 5378–5387. 10.1021/acs.jproteome.5b00932.

31. Meier, F., Brunner, A.-D., Koch, S., Koch, H., Lubeck, M., Krause, M., Goedecke, N., Decker, J., Kosinski, T., Park, M.A., et al. (2018). Online Parallel Accumulation-Serial Fragmentation (PASEF) with a Novel Trapped Ion Mobility Mass Spectrometer. Mol Cell Proteomics 17, 2534–2545. 10.1074/mcp.TIR118.000900.

32. Phulphagar, K.M., Ctortecka, C., Jacome, A.S.V., Klaeger, S., Verzani, E.K., Hernandez, G.M., Udeshi, N.D., Clauser, K.R., Abelin, J.G., and Carr, S.A. (2023). Sensitive, High-Throughput HLA-I and HLA-II Immunopeptidomics Using Parallel Accumulation-Serial Fragmentation Mass Spectrometry. Mol Cell Proteomics 22, 100563. 10.1016/j.mcpro.2023.100563.

33. Hoenisch Gravel, N., Nelde, A., Bauer, J., Mühlenbruch, L., Schroeder, S.M., Neidert, M.C., Scheid, J., Lemke, S., Dubbelaar, M.L., Wacker, M., et al. (2023). TOFIMS mass spectrometry-based immunopeptidomics refines tumor antigen identification. Nat Commun 14, 7472. 10.1038/s41467-023-42692-7.

34. Wahle, M., Thielert, M., Zwiebel, M., Skowronek, P., Zeng, W.-F., and Mann, M. (2024). IMBAS-MS Discovers Organ-Specific HLA Peptide Patterns in Plasma. Mol Cell Proteomics 23, 100689. 10.1016/j.mcpro.2023.100689.

35. Hartman, K., Steiner, G., Looney, C.M., Siegel, M., Bray-French, K., Brix, K., Springer, S., Hickling, T.P., Janssen, N., Ducret, A., et al. (2026). Clinical MAPPs: a personalized healthcare-driven assay for the direct identification of potential T cell epitopes in patients. Front. Immunol. 17. 10.3389/fimmu.2026.1879253.

36. Lim Kam Sian, T.C.C., Goncalves, G., Steele, J.R., Shamekhi, T., Bramberger, L., Jin, D., Shahbazy, M., Purcell, A.W., Ramarathinam, S., Stoychev, S., et al. (2023). SAPrIm, a semi-automated protocol for mid-throughput immunopeptidomics. Front. Immunol. 14. 10.3389/fimmu.2023.1107576.

37. Sanchez-Mazas, A., Nunes, J.M., Di, D., Dominguez, E.A., Gerbault, P., Faye, N.K., Almawi, W., Andreani, M., Arrieta-Bolanos, E., Augusto, D.G., et al. (2024). The most frequent HLA alleles around the world: A fundamental synopsis. Best Practice & Research Clinical Haematology 37, 101559. 10.1016/j.beha.2024.101559.

38. Skowronek, P., Thielert, M., Voytik, E., Tanzer, M.C., Hansen, F.M., Willems, S., Karayel, O., Brunner, A.-D., Meier, F., and Mann, M. (2022). Rapid and In-Depth Coverage of the (Phospho-)Proteome With Deep Libraries and Optimal Window Design for dia-PASEF. Mol Cell Proteomics 21, 100279. 10.1016/j.mcpro.2022.100279.

39. Adams, C., Gabriel, W., Laukens, K., Picciani, M., Wilhelm, M., Bittremieux, W., and Boonen, K. (2024). Fragment ion intensity prediction improves the identification rate of non-tryptic peptides in timsTOF. Nat Commun 15, 3956. 10.1038/s41467-024-48322-0.

40. Reynisson, B., Alvarez, B., Paul, S., Peters, B., and Nielsen, M. (2020). NetMHCpan-4.1 and NetMHCIIpan-4.0: improved predictions of MHC antigen presentation by concurrent motif deconvolution and integration of MS MHC eluted ligand data. Nucleic Acids Res 48, W449–W454. 10.1093/nar/gkaa379.

41. Tadros, D.M., Eggenschwiler, S., Racle, J., and Gfeller, D. (2023). The MHC Motif Atlas: a database of MHC binding specificities and ligands. Nucleic Acids Res 51, D428–D437. 10.1093/nar/gkac965.

42. R Core Team (2025) (R Foundation for Statistical Computing).

43. Kyte, J., and Doolittle, R.F. (1982). A simple method for displaying the hydropathic character of a protein. Journal of Molecular Biology 157, 105–132. 10.1016/0022-2836(82)90515-0.

44. Crooks, G.E., Hon, G., Chandonia, J.-M., and Brenner, S.E. (2004). WebLogo: a sequence logo generator. Genome Res 14, 1188–1190. 10.1101/gr.849004.

45. Schneider, T.D., and Stephens, R.M. (1990). Sequence logos: a new way to display consensus sequences. Nucleic Acids Res 18, 6097–6100. 10.1093/nar/18.20.6097.

46. Yi, X., Liao, Y., Wen, B., Li, K., Dou, Y., Savage, S.R., and Zhang, B. (2021). caAtlas: An immunopeptidome atlas of human cancer. iScience 24, 103107. 10.1016/j.isci.2021.103107.

47. Pak, H., Michaux, J., Huber, F., Chong, C., Stevenson, B.J., Müller, M., Coukos, G., and Bassani-Sternberg, M. (2021). Sensitive Immunopeptidomics by Leveraging Available Large-Scale Multi-HLA Spectral Libraries, Data-Independent Acquisition, and MS/MS Prediction. Mol Cell Proteomics 20, 100080. 10.1016/j.mcpro.2021.100080.

48. Barbosa, J.A., Kamarck, M.E., Biro, P.A., Weissman, S.M., and Ruddle, F.H. (1982). Identification of human genomic clones coding the major histocompatibility antigens HLA-a2 and HLA-B7 by DNA-mediated gene transfer. Proceedings of the National Academy of Sciences 79, 6327–6331. 10.1073/pnas.79.20.6327.

49. Gomez-Zepeda, D., Arnold-Schild, D., Beyrle, J., Declercq, A., Gabriels, R., Kumm, E., Preikschat, A., Łącki, M.K., Hirschler, A., Rijal, J.B., et al. (2024). Thunder-DDA-PASEF enables high-coverage immunopeptidomics and is boosted by MS2Rescore with MS2PIP timsTOF fragmentation prediction model. Nat Commun 15, 2288. 10.1038/s41467-024-46380-y.

50. Pandey, K., Ramarathinam, S.H., and Purcell, A.W. (2021). Isolation of HLA Bound Peptides by Immunoaffinity Capture and Identification by Mass Spectrometry. Curr Protoc 1, e92. 10.1002/cpz1.92.

51. Ellis, C., Viodé, A., Pfeiffer, A., Yang, L., Pepelnjak, M., Rosenberger, G., Shichkova, P., Marx, K., Below, C., and Bruderer, R. (2026). Abstract 7663: Discovery of tumor-specific and neoantigenic peptides in cancer tissue samples using mass spectrometry-based immunopeptidomic. Cancer Res 86, 7663. 10.1158/1538-7445.AM2026-7663.

52. Date, A., Schuhmacher, A., Lu, J., Berezina, D., Tate, E.W., Barnard, A., and Houghton, J.W. (2026). Optimized Sample Handling Minimizes Peptide Adsorption to Plastics to Enable High Sensitivity Evosep Based Chemical Proteomics. PROTEOMICS 26, 16–23. 10.1002/pmic.70154.

53. Battellino, T., Ogata, K., Spicer, V., Ishihama, Y., and Krokhin, O. (2023). Acetic Acid Ion Pairing Additive for Reversed-Phase HPLC Improves Detection Sensitivity in Bottom-up Proteomics Compared to Formic Acid. J. Proteome Res. 22, 272–278. 10.1021/acs.jproteome.2c00388.

54. Bassani-Sternberg, M., Bräunlein, E., Klar, R., Engleitner, T., Sinitcyn, P., Audehm, S., Straub, M., Weber, J., Slotta-Huspenina, J., Specht, K., et al. (2016). Direct identification of clinically relevant neoepitopes presented on native human melanoma tissue by mass spectrometry. Nat Commun 7, 13404. 10.1038/ncomms13404.

55. Marino, F., Semilietof, A., Michaux, J., Pak, H.-S., Coukos, G., Müller, M., and Bassani-Sternberg, M. (2020). Biogenesis of HLA Ligand Presentation in Immune Cells Upon Activation Reveals Changes in Peptide Length Preference. Front Immunol 11, 1981. 10.3389/fimmu.2020.01981.

56. Da Gama Duarte, J., Woods, K., Quigley, L.T., Deceneux, C., Tutuka, C., Witkowski, T., Ostrouska, S., Hudson, C., Tsao, S.C.-H., Pasam, A., et al. (2021). Ropporin-1 and 1B Are Widely Expressed in Human Melanoma and Evoke Strong Humoral Immune Responses. Cancers (Basel) 13, 1805. 10.3390/cancers13081805.

57. Chong, C., Müller, M., Pak, H., Harnett, D., Huber, F., Grun, D., Leleu, M., Auger, A., Arnaud, M., Stevenson, B.J., et al. (2020). Integrated proteogenomic deep sequencing and analytics accurately identify non-canonical peptides in tumor immunopeptidomes. Nat Commun 11, 1293. 10.1038/s41467-020-14968-9.

58. Tabb, D.L., Kaniyar, M.H., Bringas, O.G.R., Shin, H., Di Stefano, L., Taylor, M.S., Xie, S., Yilmaz, O.H., and LaCava, J. (2024). Interrogating data-independent acquisition LC–MS/MS for affinity proteomics. J Proteins Proteom 15, 281–298. 10.1007/s42485-024-00166-4.

59. Bruderer, R., Bernhardt, O.M., Gandhi, T., Miladinović, S.M., Cheng, L.-Y., Messner, S., Ehrenberger, T., Zanotelli, V., Butscheid, Y., Escher, C., et al. (2015). Extending the Limits of Quantitative Proteome Profiling with Data-Independent Acquisition and Application to Acetaminophen-Treated Three-Dimensional Liver Microtissues *[S]. Molecular & Cellular Proteomics 14, 1400–1410. 10.1074/mcp.M114.044305.

60. Zhang, B., and Bassani-Sternberg, M. (2023). Current perspectives on mass spectrometry-based immunopeptidomics: the computational angle to tumor antigen discovery. J Immunother Cancer 11, e007073. 10.1136/jitc-2023-007073.

61. Shahbazy, M., Ramarathinam, S.H., Illing, P.T., Jappe, E.C., Faridi, P., Croft, N.P., and Purcell, A.W. (2023). Benchmarking Bioinformatics Pipelines in Data-Independent Acquisition Mass Spectrometry for Immunopeptidomics. Molecular & Cellular Proteomics 22. 10.1016/j.mcpro.2023.100515.

62. Willems, P., Staes, A., Miret-Casals, L., Demichev, V., Devos, S., and Impens, F. (2025). Data-Independent Immunopeptidomics Discovery of Low-Abundant Bacterial Epitopes. J Proteome Res 24, 6295–6304. 10.1021/acs.jproteome.5c00449.

63. Vo, T.H., McNeela, E., O’Donovan, O., Rani, S., and Mehta, J.P. (2025). Artificial Intelligence and the Evolving Landscape of Immunopeptidomics. Proteomics Clin Appl 19, e70018. 10.1002/prca.70018.

64. Klingeberg, M., Krisp, C., Fritzsche, S., Schallenberg, S., Hornburg, D., and Coscia, F. (2026). An Ultrasensitive Spatial Tissue Proteomics Workflow Exceeding 100 Proteomes Per Day. Molecular & Cellular Proteomics 25, 101489. 10.1016/j.mcpro.2025.101489.

65. Oliinyk, D., Gurung, H.R., Zhou, Z., Leskoske, K., Rose, C.M., and Klaeger, S. (2025). diaPASEF Analysis for HLA-I Peptides Enables Quantification of Common Cancer Neoantigens. Mol Cell Proteomics 24, 100938. 10.1016/j.mcpro.2025.100938.

66. Mei, S., Li, F., Leier, A., Marquez-Lago, T.T., Giam, K., Croft, N.P., Akutsu, T., Smith, A.I., Li, J., Rossjohn, J., et al. (2020). A comprehensive review and performance evaluation of bioinformatics tools for HLA class I peptide-binding prediction. Brief Bioinform 21, 1119–1135. 10.1093/bib/bbz051.

