## Supplementary figures S1-7 for "Highly Sensitive, Accelerated and Bias-Aware HLA class I and II Immunopeptidomics Methodology Benchmarked Utilizing dda- and dia-PASEF"

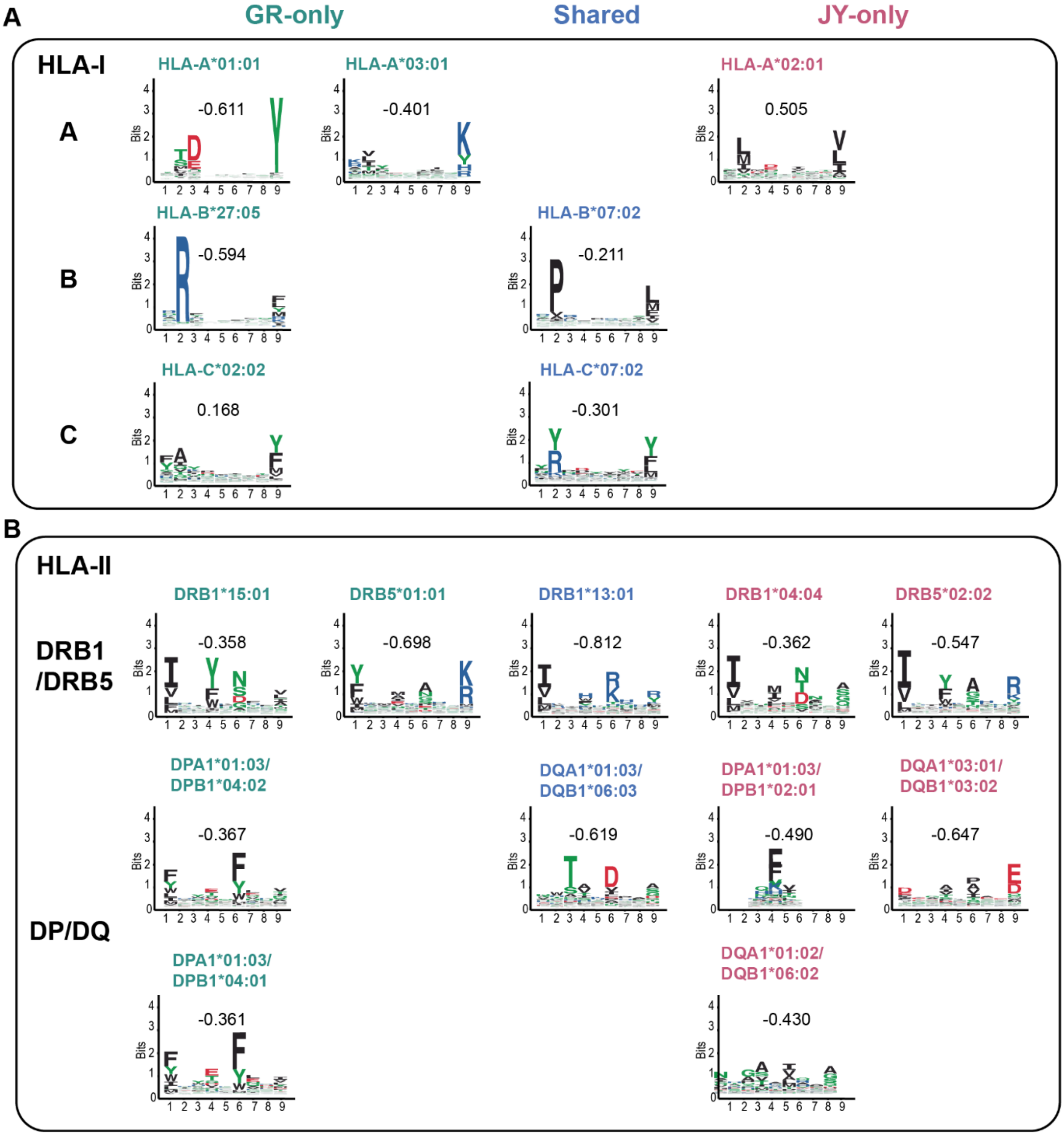


***Figure S1. HLA class I (A) and II (B) allele expression across the JY and GR cell lines.*** *Motifs are extracted from MHCmotifAtlas* (www.MHCmotifAtlas.org)[41]*. Calculated (RStudio) GRAVY score for each allele based on unmodified ligands associated with each allotype available on MHCmotifAtlas is shown.*

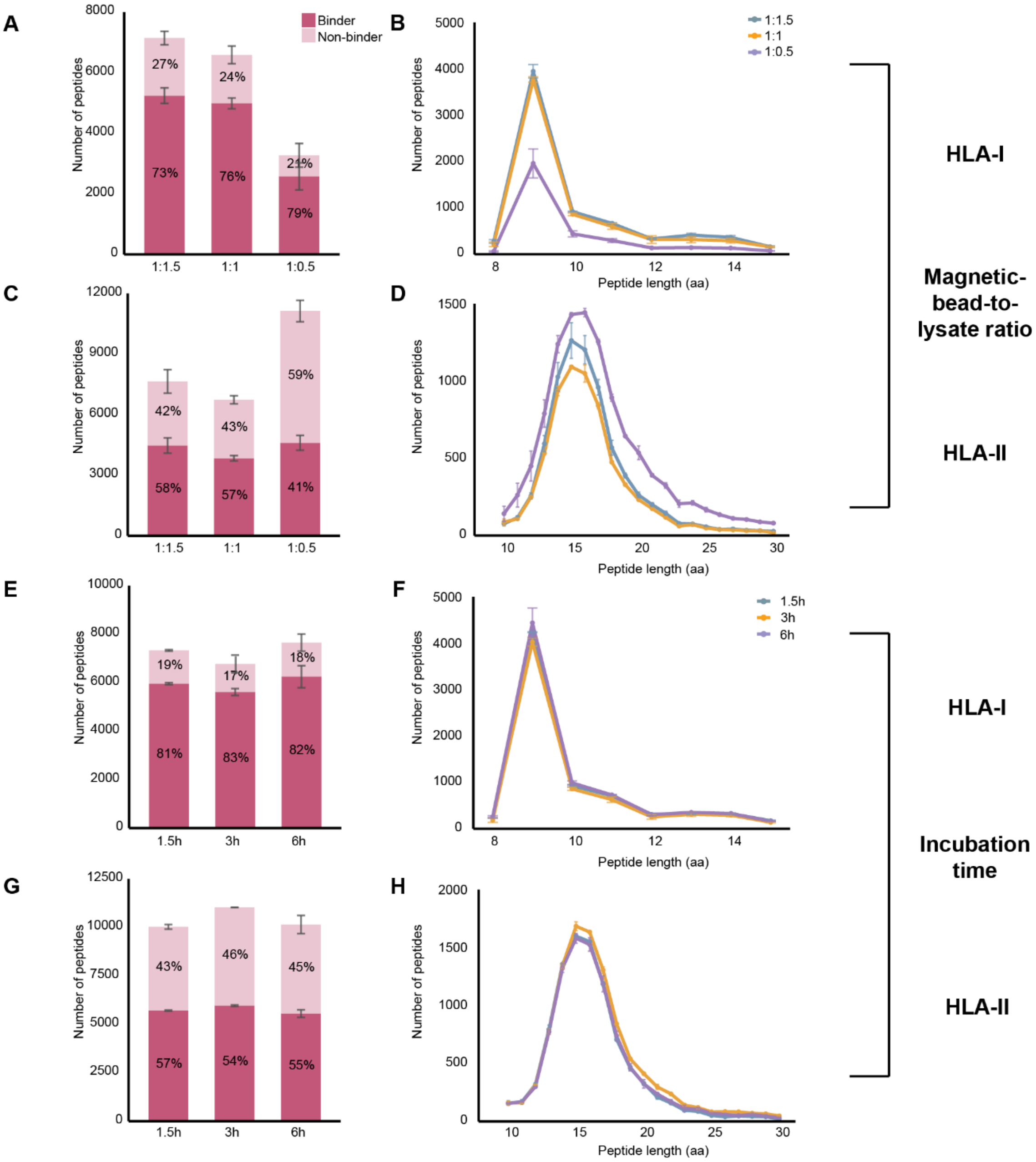


***Figure S2. Methodology optimization of the magnetic bead-based IP.*** *(**A**) Mean±SD bar plots with binders (%Rank<2) and non-binders, for JY class I immunopeptidome showcasing the peptide yields for different magnetic bead-to-volume ratios and **(B)** HLA-I peptide length distribution. Plots **(C)** and **(D)** show the same for HLA-II immunopeptidomes. (**E**) Mean±SD bar plots with binders and non-binders, for JY class I immunopeptidome showcasing the peptide yields for different incubation times tested and **(F)** HLA-I peptide length distribution. Plots **(G)** and **(H)** show the same for HLA-II immunopeptidomes.*

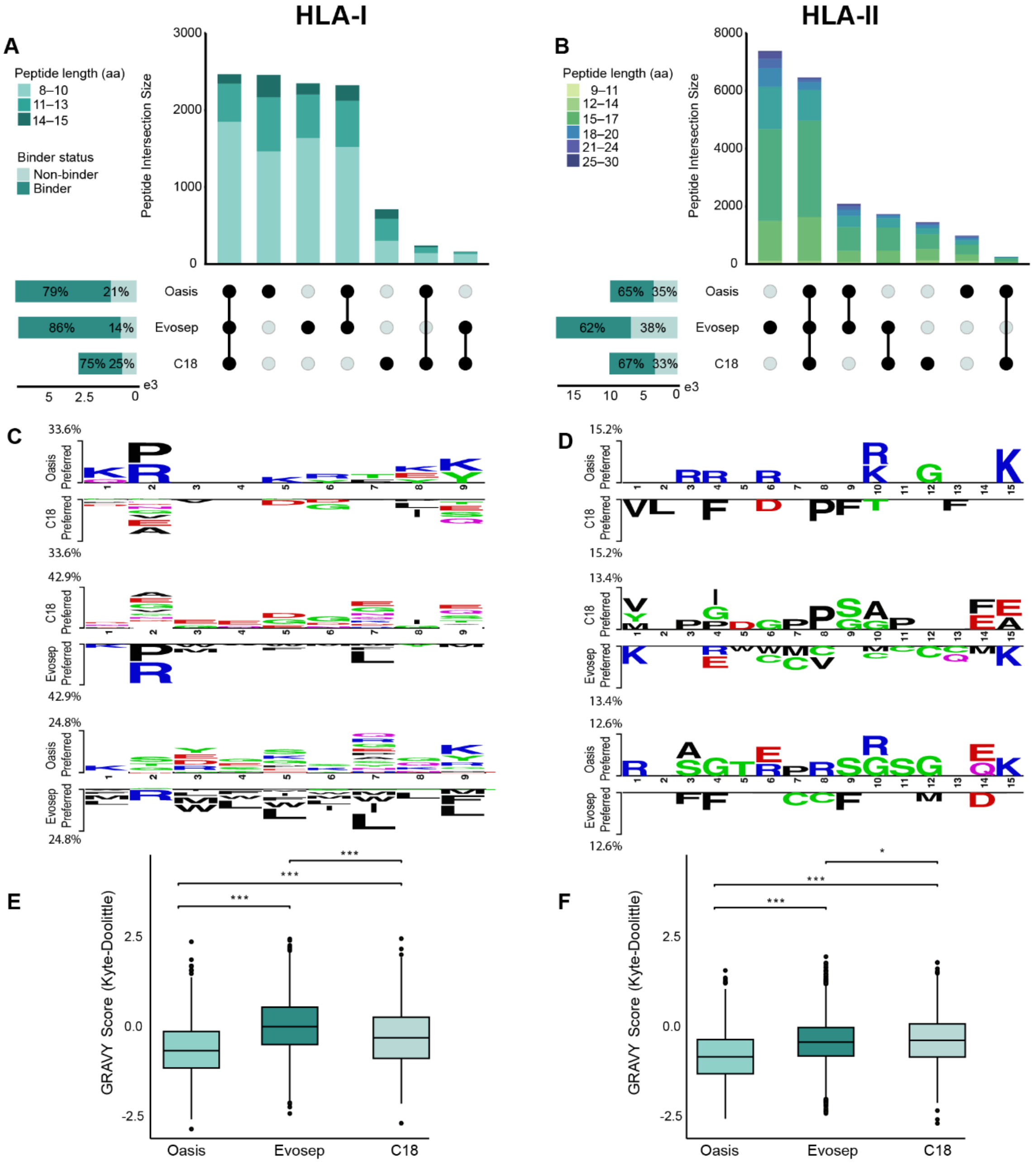


***Figure S3. Purification strategy introduces bias in the physicochemical properties of the recovered GR HLA-I and -II immunopeptidomes.*** *UpSet plot showing the overlap of identified peptides across the three purification methods (C18, Oasis, Evosep), grouped by peptide length, with predicted binder frequencies (NetMHCpan 4.2, %Rank < 2) shown as percentages, for GR cell line HLA-I and (**B**) HLA-II. **(C)** Sequence motifs of overrepresented amino acids among peptides unique to the purification method. The top and bottom motifs show the enriched motifs for peptides unique to each purification method, were with Two Sample Logo ($p < 0.05$), for HLA-I and **(D)** HLA-II. **(E)** Mean GRAVY index score (Kyte-Doolittle) for peptides unique to each purification approach, shown as box and whisker plots; significance was assessed by pairwise Welch t-test ($p < 0.05$), for HLA-I and **(F)** HLA-II.*

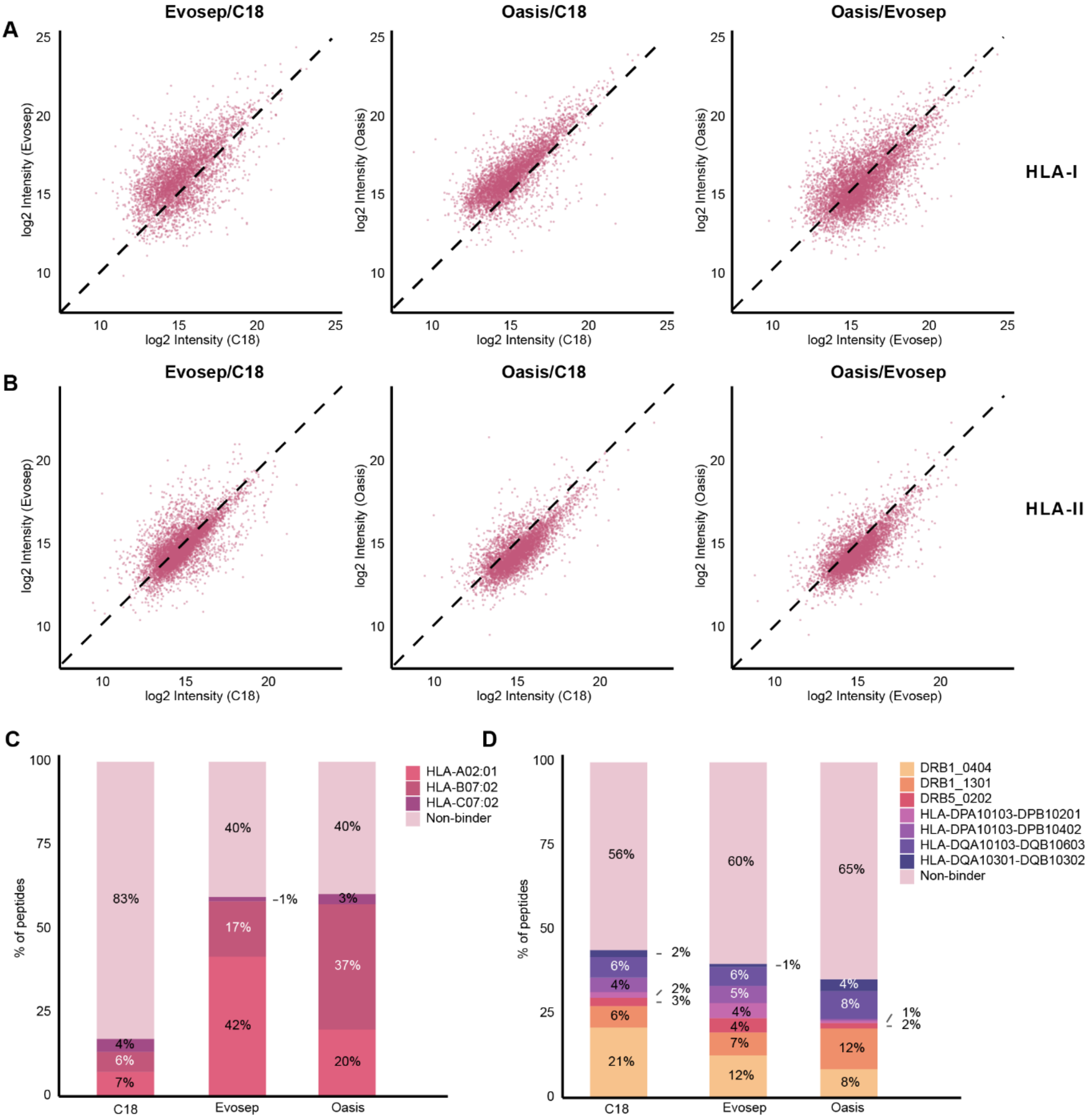


***Figure S4. Purification strategy introduces bias in peptide abundance and binding specificity of the recovered JY HLA-I and -II immunopeptidomes. (A)*** *Scatter plots showing the overlapping peptides of the purification methods against each other within the JY immunopeptidome for HLA-I and* ***(B)*** *HLA-II. (****C)*** *Binding prediction of the peptides unique to the purification method (C18, Evosep, Oasis) for HLA-I and* ***(D)*** *HLA-II (NetMHCpan 4.2, NetMHCIIpan 4.3, Rank<2%).*

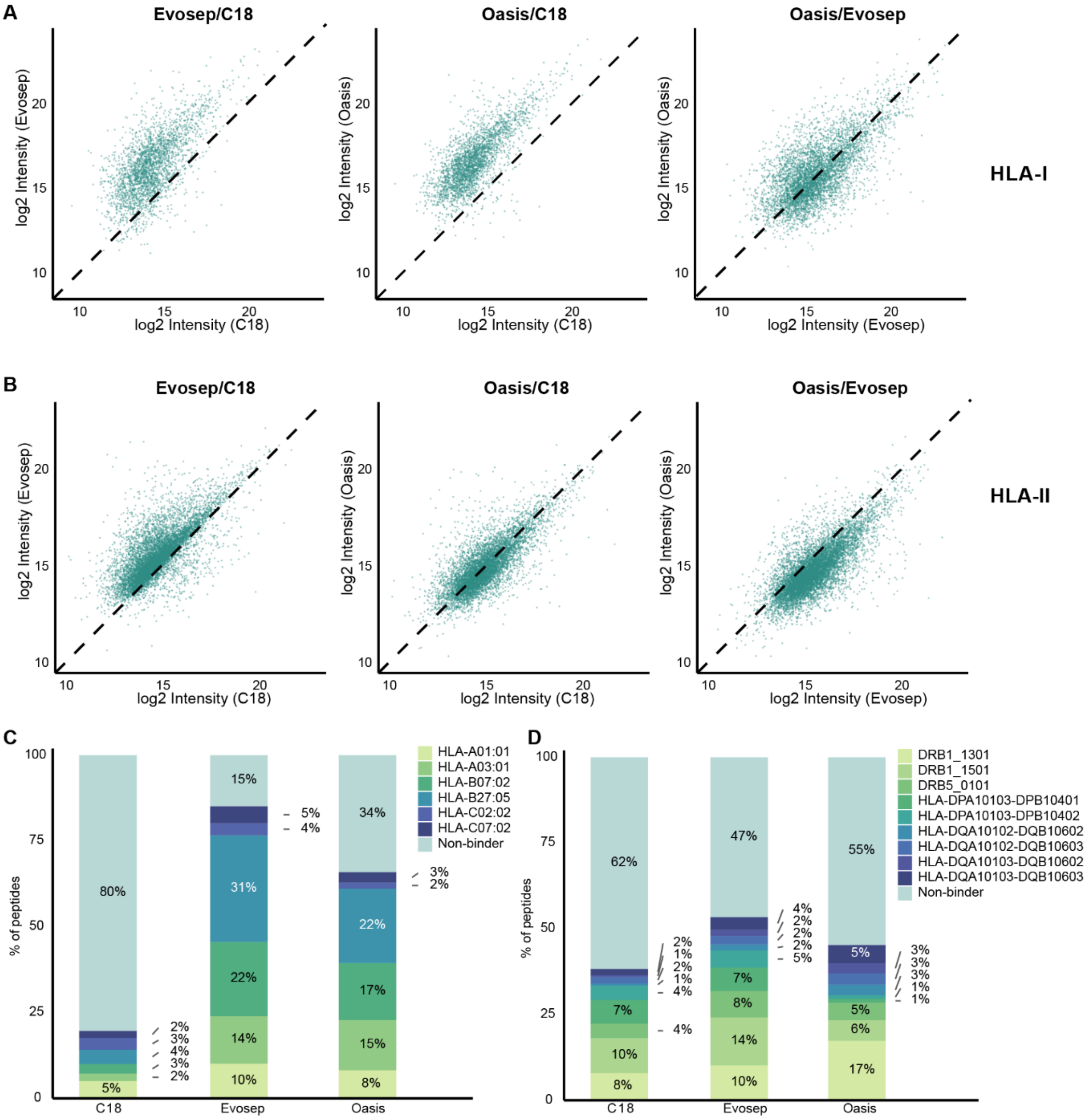


***Figure S5. Purification strategy introduces bias in peptide abundance and binding specificity of the recovered GR HLA-I and -II immunopeptidomes. (A)*** *Scatter plots showing the overlapping peptides of the purification methods against each other within the GR immunopeptidome for HLA-I and* ***(B)*** *HLA-II. (****C)*** *Binding prediction of the peptides unique to the purification method (C18, Evosep, Oasis) for HLA-I and* ***(D)*** *HLA-II (NetMHCpan 4.2, NetMHCIIpan 4.3, Rank<2%).*

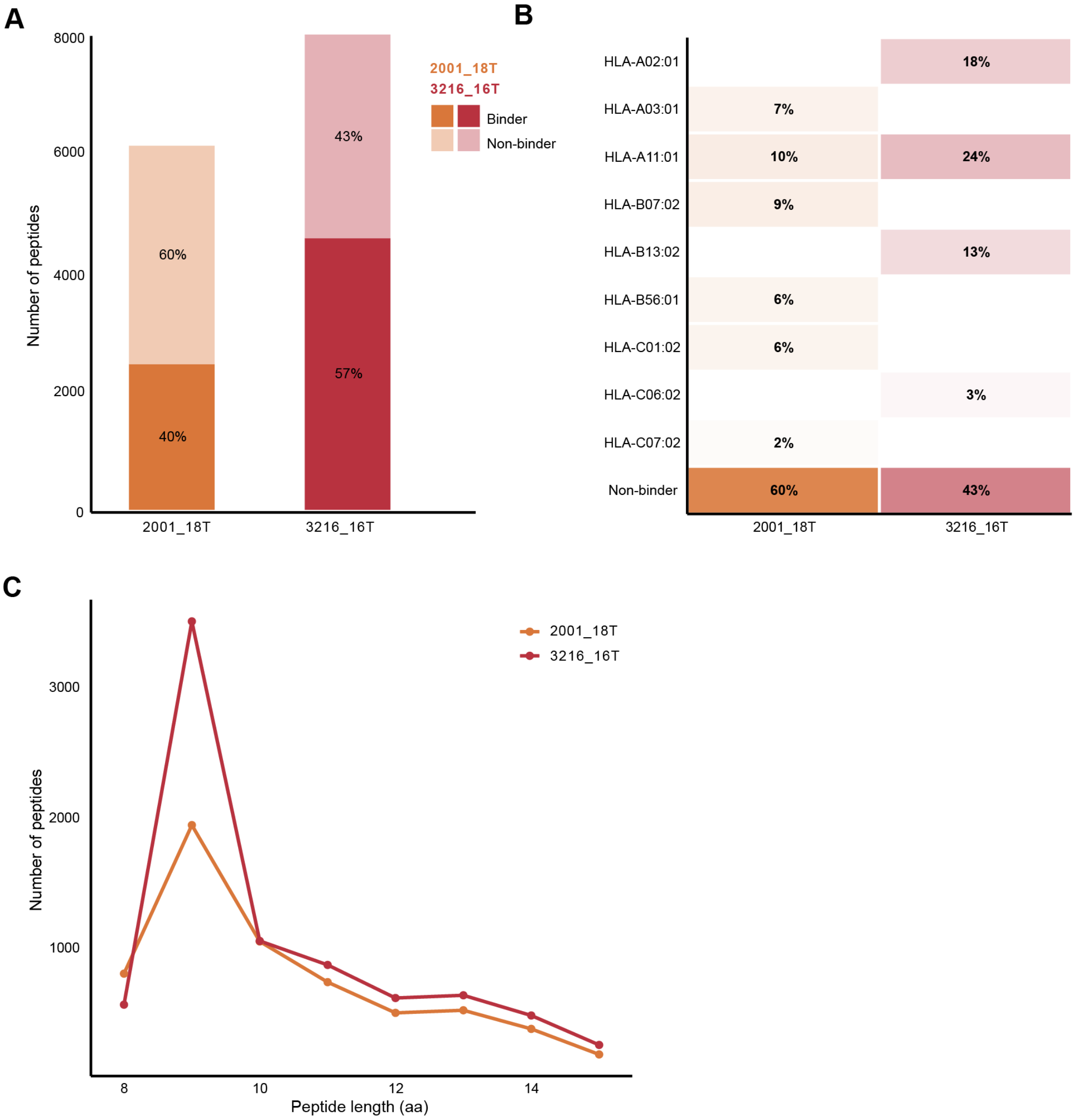


***Figure S6. Extended sensitivity on clinical tumor samples utilizing optimized workflow. (A)*** *Bar plot showcasing the peptide yield and binding specificity for HLA-I tumor immunopeptides across the two melanoma tissues. (**B**) Peptide length distribution for class I tissue immunopeptides. (**C**) Heat map showing allele-specific distribution of the HLA-I alleles specific to the patients.*

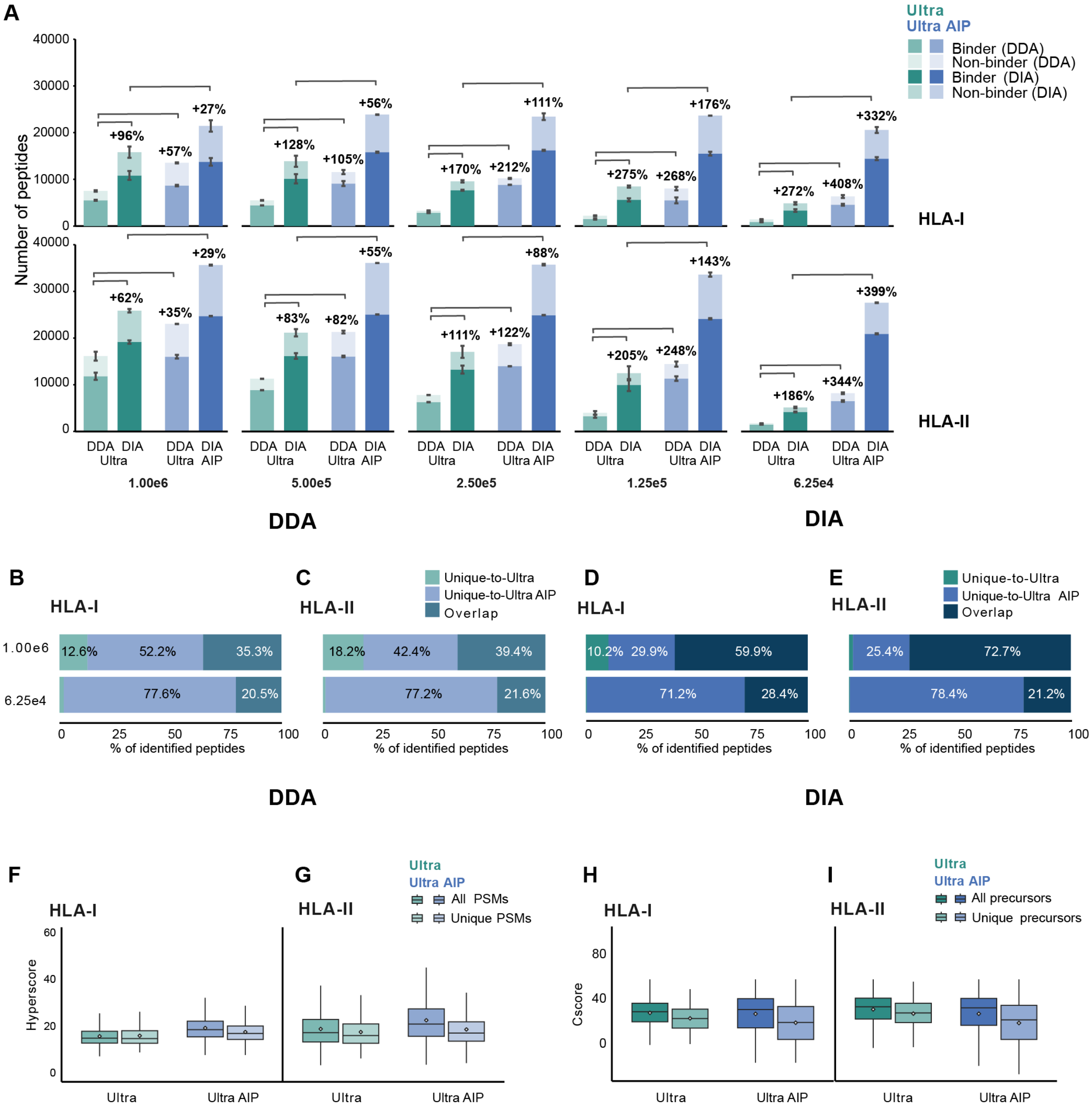


***Figure S7.*** **Enhanced sensitivity and recovery of HLA-I and HLA-II immunopeptidome utilizing fine-tuned dda- and dia-PASEF on the timsUltra AIP.** *(**A**) Mean±SD bar plots with binders and non-binders, with timsTOF Ultra and timsUltra AIP shown side by side in dda and dia for both GR HLA-I (top) and HLA-II (bottom). Labels above the bar represent the increase in predicted binders over timsUltra dia over dda, and timsUltra AIP over timsUltra (per acquisition mode). **(B)** Overlap between peptide identifications obtained on the timsTOF Ultra and timsUltra AIP, shown as the percentage of all peptides identified at a given input (1.0e6 and 6.25e4) for HLA-I and **(C)** HLA-II, acquired by dda-PASEF or dia-PASEF **(HLA-I; D, HLA-II; E).** Each bar partitions to peptides into those identified uniquely on the timsTOF Ultra or on the timsUltra AIP and overlapping peptides. **(F)** Mean Hyperscore across all PSMs and unique to the instrument for pooled GR HLA-I- and **(G)** HLA-II-bound immunopeptidomes**. (H)** Mean Cscore across all Precursors and unique to the instrument for pooled GR HLA-I- and **(I)** HLA-II-bound immunopeptidomes**.***
